# CISH Deficiency Alters Immunometabolic Homeostasis and Microbiota–Bile Acid Associations Along the Zebrafish Gut–Liver Axis

**DOI:** 10.64898/2026.12.20.775527

**Authors:** Jialin Li, Guangxin Wang, Deinyefa Godfree Igbiriki, Yuhang Liu, Nan Wu, Jiuwu Yin, Lei Zhang, Jinping Duan, Junheng Liu, Yuhang Hu, Zhixian Qiao, Yingyin Cheng, Wanting Zhang, Jorge Galindo-Villegas, Xiao-Qin Xia

## Abstract

Cytokine-inducible SH2-containing protein (CISH) negatively regulates JAK–STAT signaling, but its role in vertebrate immunometabolism remains unclear. We investigated CISH deficiency in zebrafish using physiological, transcriptomic, microbiome and metabolomic analyses. Mutants exhibited reduced growth, altered postprandial glycemia, increased mass-specific oxygen consumption and tissue-dependent STAT5 phosphorylation. Hepatic and intestinal transcriptomes revealed tissue-specific changes in metabolic and immune-related pathways, accompanied by reduced intestinal *Cetobacterium* and increased *Vibrio* abundance. Bile-acid profiling identified nominal differences, including detection of lithocholic acid 3-sulfate only in *cish* mutants, but none survived multiple-testing correction. Integrated analyses identified correlations among microbial taxa, bile acids and host metabolic genes. In germ-free larvae, CISH deficiency was associated with higher expression of bile-acid-, glucose-metabolism- and cytokine-related genes than in germ-free wild-type larvae. Mono-colonization with *Cetobacterium somerae* elicited genotype-dependent transcriptional responses, including markedly higher glycolysis-associated gene expression in mutants. Comparison with *socs8* mutants revealed distinct molecular signatures, although functional divergence remains unconfirmed. These findings support the role for zebrafish CISH in immunometabolic regulation along the gut–liver axis, with member-specific divergence.

## 1. Introduction

The SOCS family attenuates Janus kinase (JAK)–STAT signaling through SH2 domain–mediated docking and SOCS box–dependent ubiquitination of activated receptor complexes (Krebs and Hilton, 2001; Yoshimura et al., 1995). Thus, immune regulation is a fundamental function of SOCS proteins. Type II SOCSs, including SOCS1-3 and CISH, play roles in controlling both metabolic and immunoregulatory processes and are also implicated in immune dysregulation associated with metabolic disorders, such as diabetes (Liu et al., 2026).

Type II SOCS regulate inflammatory and insulin signaling, and their dysregulation contributes to insulin resistance (Emanuelli et al., 2001; Rui et al., 2002). Unlike SOCS1 and SOCS3, which contain an additional kinase inhibitory region (KIR), CISH has the conserved structural organization characteristic of SOCS proteins, including an SH2 domain, a C-terminal SOCS box, an extended SH2 subdomain (ESS), and a variable N-terminal region (Sharma and Larkin, 2019). CISH can recognize phosphotyrosine-containing signaling complexes through its SH2 domain and recruit ubiquitin-associated machinery through its SOCS box, thereby modulating the magnitude and duration of cytokine signaling rather than simply terminating it (Yoshimura et al., 1995). These properties make CISH particularly relevant for understanding how cytokine-feedback regulation intersects with metabolic homeostasis.

In mammals, CISH is represented by a single gene, and accumulating evidence indicates that its functions extend beyond conventional cytokine-feedback regulation. Altered CISH activity has been associated with changes in insulin signaling and glucose metabolism, whereas hepatic CISH has been implicated in the regulation of gluconeogenic pathways (Hu et al., 2023; Ueki et al., 2004; Xiao et al., 2022). Teleost fishes provide an additional evolutionary context in which to examine these functions because the teleost-specific whole-genome duplication generated duplicated copies of many regulatory genes (Glasauer and Neuhauss, 2014; Wang et al., 2011). Zebrafish (Danio rerio) also possess cish and socs8, two related members of the CISH/SOCS family, suggesting possible evolutionary functional diversity. Our previous study provided insights into SOCS8 function (Shan et al., 2023). Gene duplication frequently drives sub- or neo-functionalization through divergence in expression or biochemical specificity (Braasch et al., 2016), raising the possibility that CISH and SOCS8 have acquired non-redundant metabolic functions that cannot be inferred from single-gene mammalian models.

Zebrafish provide a well-established vertebrate model for studying immunometabolic regulation, combining genetic tractability with conserved metabolic pathways and established models of hepatic steatosis, inflammation, and insulin dysfunction. In elovl2 mutant zebrafish, a DHA biosynthesis-deficient model, dysregulated lipid metabolism, metabolic dysfunction-associated fatty liver disease (MAFLD)-like features, and ferroptosis-mediated hepatic cell death were observed (Li et al., 2024). Zebrafish SOCS8 deficiency can mimic MAFLD-like progression, from nonalcoholic fatty liver (NAFL) to nonalcoholic steatohepatitis (NASH), accompanied by alterations along the gut–liver axis (Zhu et al., 2026). MAFLD and diabetes share a common pathological feature: chronic low-grade inflammation, termed “metaflammation,” which is associated with disrupted glucose and lipid homeostasis across the gut, liver, and adipose tissue (Gregor and Hotamisligil, 2011). In zebrafish, it remains unclear whether the functions of CISH and its paralogue SOCS8 have been conserved or have diverged following duplication.

Interactions between the microbiota and the host play a key role along the gut–liver axis. Intestinal microbes convert host primary bile acids into secondary bile acids, which are absorbed via the enterohepatic circulation and send signals via the nuclear receptor FXR and the membrane receptor TGR5 (Agus et al., 2021; Fuchs et al., 2025; Wahlstrom et al., 2016). Intestinal FXR activation induces fibroblast growth factor 15 (FGF15, known as FGF19 in humans), which is transported through the circulation to the liver and activates FGFR4/β-Klotho signaling to suppress CYP7A1-mediated bile acid synthesis. This enterohepatic feedback pathway integrates intestinal bile acid sensing with hepatic cholesterol metabolism and contributes to regulation of hepatic lipid and glucose homeostasis (Fuchs et al., 2025; Inagaki et al., 2005). In parallel, activation of TGR5 by bile acids in enteroendocrine L cells stimulates the secretion of glucagon-like peptide-1 (GLP-1), which can influence insulin secretion (Kuipers et al., 2014; Thomas et al., 2009). Therefore, microbiota-dependent modification of bile acid composition provides a signaling route through which intestinal microbial alterations can influence hepatic metabolism and energy balance.

In the present study, we generated *cish*^−/−^ zebrafish and compared their phenotype with WT animals and, where appropriate, with *socs8*^−/−^ zebrafish to investigate the physiological and molecular functions of duplicated zfCISH (zebrafish CISH) members. We integrated growth and metabolic phenotyping, histopathology, protein-signaling analyses, transcriptomics, predicted lncRNA–miRNA–mRNA regulatory networks, 16S rRNA gene sequencing, targeted bile-acid metabolomics, and cross-omic correlation analysis. We specifically examined whether CISH deficiency alters systemic metabolism and gut–liver homeostasis and whether CISH and SOCS8 deficiencies generate distinct molecular and metabolic phenotypes. This integrated analysis provides a framework for understanding how duplication and functional divergence of SOCS family regulators may have shaped immunometabolic regulation in teleost vertebrates.

## 2. Methods and materials

### 2.1 Phylogenetic analysis of CISH and SOCS8

CISH and SOCS8 protein sequences from fish and mammals were retrieved from public databases and aligned using Clustal Omega. Phylogenetic trees were constructed in MEGA7 using the neighbour-joining method, amino-acid p-distances, pairwise deletion, and 1,000 bootstrap replicates (Wu et al., 2020). Zebrafish SOCS2 (ABM68034.1) served as the outgroup. Pairwise sequence identities were calculated from the alignment.

### 2.2 Protein structure analysis and molecular docking of zebrafish CISH and SOCS8

AlphaFold models of zebrafish CISH (Q08BW5) and SOCS8 (A9JRX2) were analyzed using PyMOL 3.1.6.1. Full-length and SH2-domain structures were compared, focusing on the FLVRES motif and predicted phosphotyrosine-binding pocket. Electrostatic potentials were calculated using APBS.

The STAT5 pY698 phosphopeptide (KAVDG-pY-VKPQIKQVV) was docked using HADDOCK 2.4 following established procedures (Honorato et al., 2021; Honorato et al., 2024), with phosphotyrosine and SH2 pocket residues defined as active restraints. Docked complexes were evaluated using HADDOCK scores, interface contacts, and phosphate-coordination distances. Binding affinity was estimated using PRODIGY after substituting phosphotyrosine with tyrosine. Structural visualization was performed in PyMOL.

### 2.3 Zebrafish lines and sampling

The previously generated *socs8*^−/−^ line was used for comparison with the *cish*^−/−^ line. The *cish* knockout was generated using TALENs targeting exon 2 with a 16-bp spacer, following Huang et al. (2011). Wild-type (WT) controls were *cish*^+/+^ offspring derived from *cish*^+/−^ incrosses. Genotypes were confirmed by fin-clip PCR, and WT and mutant fish were co-housed under identical conditions. Both sexes were randomly sampled (sex unrecorded). All animal procedures were approved by the Animal Research and Ethics Committee, Institute of Hydrobiology, Chinese Academy of Sciences.

Unless otherwise stated, three-month-old fish were anesthetized with 1× MS-222 (Sigma-Aldrich). Hindgut and liver were collected for histology, qPCR, transcriptomics (n = 3 per group), and Western blotting; hindgut samples were also collected for 16S rRNA sequencing (n = 4 per group). RNA samples were stored in TRIzol at −80 °C. Tank details and sample sizes are provided in Table S9.

### 2.4 Growth, oxygen consumption, and blood glucose

Growth measurements were performed on *cish*^−/−^ and WT zebrafish maintained under identical feeding conditions from 15 to 90 days post-fertilization (dpf). Body length and weight were measured in 20 fish per genotype. Oxygen consumption was measured in five-month-old fish after five days of fasting using three replicate groups of three fish per genotype. Dissolved oxygen was measured over 6 h in sealed 1-L flasks using an LDO10103 analyzer, with fish-free blanks. Mass-specific oxygen consumption was calculated from blank-corrected oxygen depletion and normalized to fish biomass and measurement duration.

Blood glucose was measured from caudal blood using commercial glucose test strips (Johnson & Johnson Medical Devices, China), following the manufacturer’s instructions.

### 2.5 Gene expression, Western blotting, and histology

RNA extraction and qPCR were performed following(Su et al., 2026), using rpl13a as the reference gene. Primer sequences and validation details are provided in Table S4.

Western blotting was performed following Wang et al. (2022), using antibodies against pSTAT5, pAKT, PGC1α, SREBP1, and β-actin. Protein bands were visualized by enhanced chemiluminescence and quantified using ImageJ, with β-actin normalization.

Hindgut and liver histology, including H&E, AB-PAS, Oil Red O staining, and immunofluorescence, followed published protocols (Shan et al., 2023; Zhao et al., 2024). Antibodies against pSTAT3, pSTAT5, and CD4 were used for immunofluorescence. Images were acquired using Leica slide-scanning and confocal microscopy. Intestinal fold morphology, goblet-cell density, and hepatic lipid-droplet area were quantified using ImageScope and Ipwin32.

### 2.6 RNA sequencing and transcriptome analysis

Small RNA and rRNA-depleted mRNA/lncRNA libraries were prepared using standard Illumina protocols and sequenced on HiSeq 2500 (50-bp single-end) and HiSeq X Ten (150-bp paired-end) platforms, respectively. Sequence processing, transcript assembly, annotation, and downstream analyses followed (Ye et al., 2022).

### 2.7 Immune-cell-associated transcriptional signatures, and ceRNA network construction

Immune-cell-associated transcriptional signatures were estimated using single-sample gene set enrichment analysis (ssGSEA) implemented in GSVA (Barbie et al., 2009; Hanzelmann et al., 2013). Nineteen zebrafish immune-cell gene sets containing at least two matched genes were analyzed (Table S5). Genotype comparisons used Welch’s t-tests with Benjamini–Hochberg correction. These scores were interpreted as transcriptional signatures rather than direct measurements of immune-cell infiltration.

Putative competing endogenous RNA (ceRNA) networks were constructed by integrating differentially expressed mRNAs, lncRNAs, and miRNAs following (Ye et al., 2022). Networks were visualized using Cytoscape 3.7.2. Predicted interactions were not experimentally validated (Table S6).

### 2.8 Intestinal microbiota and bile-acid metabolomics

Intestinal bacterial communities were characterized by sequencing the 16S rRNA V3–V4 region from *cish*^−/−^ and WT fish (n = 4 per genotype). Sequence processing, taxonomic annotation, and microbial diversity analyses followed (Su et al., 2026), with results provided in Table S7.

For bile-acid metabolomics, pooled intestine and liver samples were collected from three-month-old WT, *cish*^−/−^, and *socs8*^−/−^ zebrafish (n = 6 per genotype). WT and *cish*^−/−^ fish were co-housed, whereas *socs8*^−/−^ fish were housed separately. Targeted bile-acid profiling was performed by MetWare using LC–MS/MS in multiple-reaction-monitoring mode (AB Sciex QTRAP 6500), with metabolite identification and quantification against reference standards (Table S8).

### 2.9 Multi-omics integration

Bile-acid data were log2-transformed and Pareto-scaled. Group separation was evaluated using principal component analysis and orthogonal partial least-squares discriminant analysis, with 200-permutation validation. Differential bile acids were identified using the Mann–Whitney U test (|log2FC| ≥ 1, nominal *p* < 0.05), with multiple-testing-adjusted significance reported separately. Spearman correlations were calculated among intestinal bacterial genera, pooled gut–liver bile acids, and intestinal gene expression (|ρ| ≥ 0.6, nominal *p* < 0.05). Genotype-specific networks were constructed using NetworkX. Analyses were performed in Python using NumPy, pandas, SciPy, and NetworkX.

### 2.10 Germ-free zebrafish derivation and *Cetobacterium somerae* mono-colonization

Germ-free zebrafish derivation and *C. somerae* mono-colonization followed (Liang et al., 2024). Germ-free WT and *cish*^−/−^ larvae were inoculated with C. somerae at 5 dpf (1 × 10 CFU/mL) and 6 dpf (1 × 10 CFU/mL). Culture purity and colonization were verified as previously described. Four groups were examined: germ-free WT, colonized WT, germ-free *cish*^−/−^, and colonized *cish*^−/−^. Whole larvae were collected at 7 dpf for RNA extraction and qPCR (n = 9 individual larvae per group).

### 2.11 Statistical analysis

Statistical analyses were performed using SPSS 26.0, GraphPad Prism 8.0, R, or Python. Data are presented as mean ± SD unless otherwise stated. Group comparisons used one-way ANOVA with appropriate post hoc tests, while RNA-seq differential expression was assessed using DESeq2-adjusted *p*-values. Microbiome beta diversity was evaluated using PERMANOVA. Bile-acid comparisons used two-sided Mann–Whitney U tests, and multi-omics associations used Spearman correlations. Germ-free qPCR comparisons were performed on ΔCt values using two-sided Welch’s t-tests with Holm adjustment within each gene. Nominal *p* < 0.05 and multiple-testing-adjusted *p* < 0.05 were distinguished where applicable.

## 3. Results

### 3.1 Phylogenetic relationships of CISH and SOCS8

Phylogenetic analysis resolved the analyzed teleost CISH and SOCS8 sequences into distinct groupings, with *D. rerio* SOCS2 positioned as the outgroup (Fig. 1A). Mammalian CISH sequences from human and mouse formed a separate, strongly supported pair (100% bootstrap support). Within the teleost sequences, several species-level relationships showed high bootstrap support, including the CISH sequences of *D. rerio* and *C. idella* (100%), *S. salar* and *O. mykiss* (100%), and *T. nigroviridis* and *T. rubripes* (99%), as well as the SOCS8 sequences of *T. nigroviridis* and *T. rubripes* (100%). Other deeper relationships within the SOCS8 grouping received lower bootstrap support. Pairwise amino-acid identity analysis further showed that *D. rerio* CISH shared 73.9% identity with *C. idella* CISH and approximately 51.0–56.2% identity with the other analyzed teleost CISH proteins, whereas *D. rerio* CISH and *D. rerio* SOCS8 shared 51.3% amino-acid identity.

**Figure 1.**
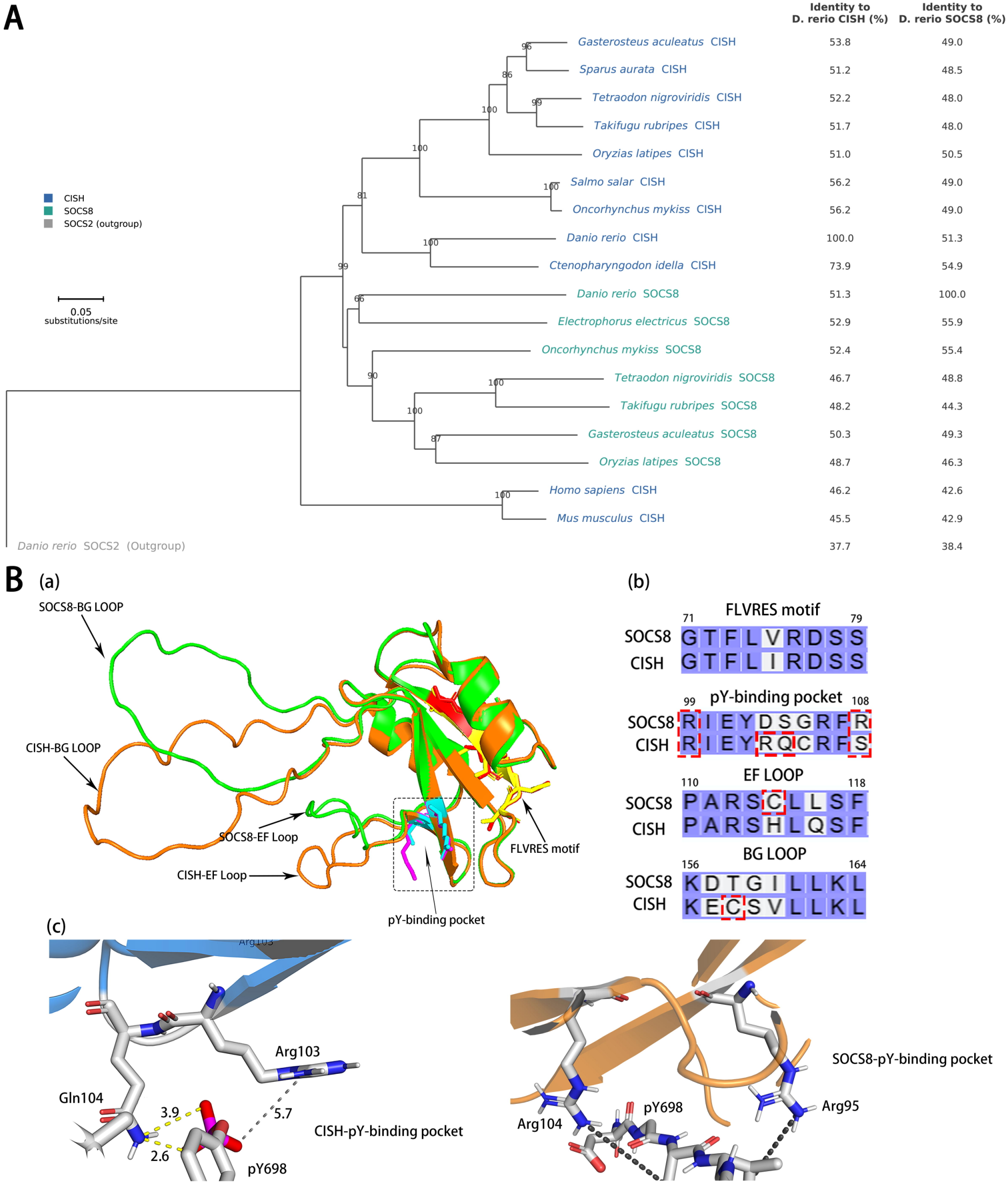
CISH and SOCS8 are duplicated SOCS-family regulators with distinct SH2-domain features. (A) Neighbor-joining phylogenetic tree of CISH and SOCS8 proteins with zebrafish SOCS2 as the outgroup. Numbers at internal nodes indicate bootstrap support (%); pairwise amino-acid sequence identities relative to D. rerio CISH and SOCS8 are shown at the right. CISH sequences comprised *Danio rerio* (AAI24529.1), *Salmo salar* (ACI68484.1), *Oncorhynchus mykiss* (CAP17276.1), *Ctenopharyngodon idella* (ADC54227.1), *Tetraodon nigroviridis* (ABM68026.1), *Gasterosteus aculeatus* (ABQ28700.1), *Sparus aurata* (XP_030275868.1), *Takifugu rubripes* (ABM68019.1), *Oryzias latipes* (ABQ53607.1), *Homo sapiens* (Q9NSE2) and *Mus musculus* (BAA06713.1); SOCS8 sequences comprised *D. rerio* (AAI55831.1), *O. mykiss* (CCC15041.1), *T. nigroviridis* (ABM68031.1), *G. aculeatus* (ABQ53604.1), *T. rubripes* (ABM68024.1), *O. latipes* (ABQ53616.1) and *Electrophorus electricus* (XP_026852234.2). (B) Structural comparison of D. rerio CISH and SOCS8. (a) Cartoon superposition of the CISH (orange) and SOCS8 (green) SH2 domain folds; the FLVRES motif (yellow) and the phosphotyrosine (pY)-binding pocket (cyan) are highlighted, and the BG and EF loops are indicated. (b) Sequence alignment of the FLVRES motif, pY-binding pocket, EF loop and BG loop of CISH and SOCS8; conserved residues are boxed. (c) Close-up view of the pY-binding pockets with the docked STAT5 pY698 phosphopeptide; dashed lines indicate putative hydrogen bonds, with distances labeled.

**Table 1.**
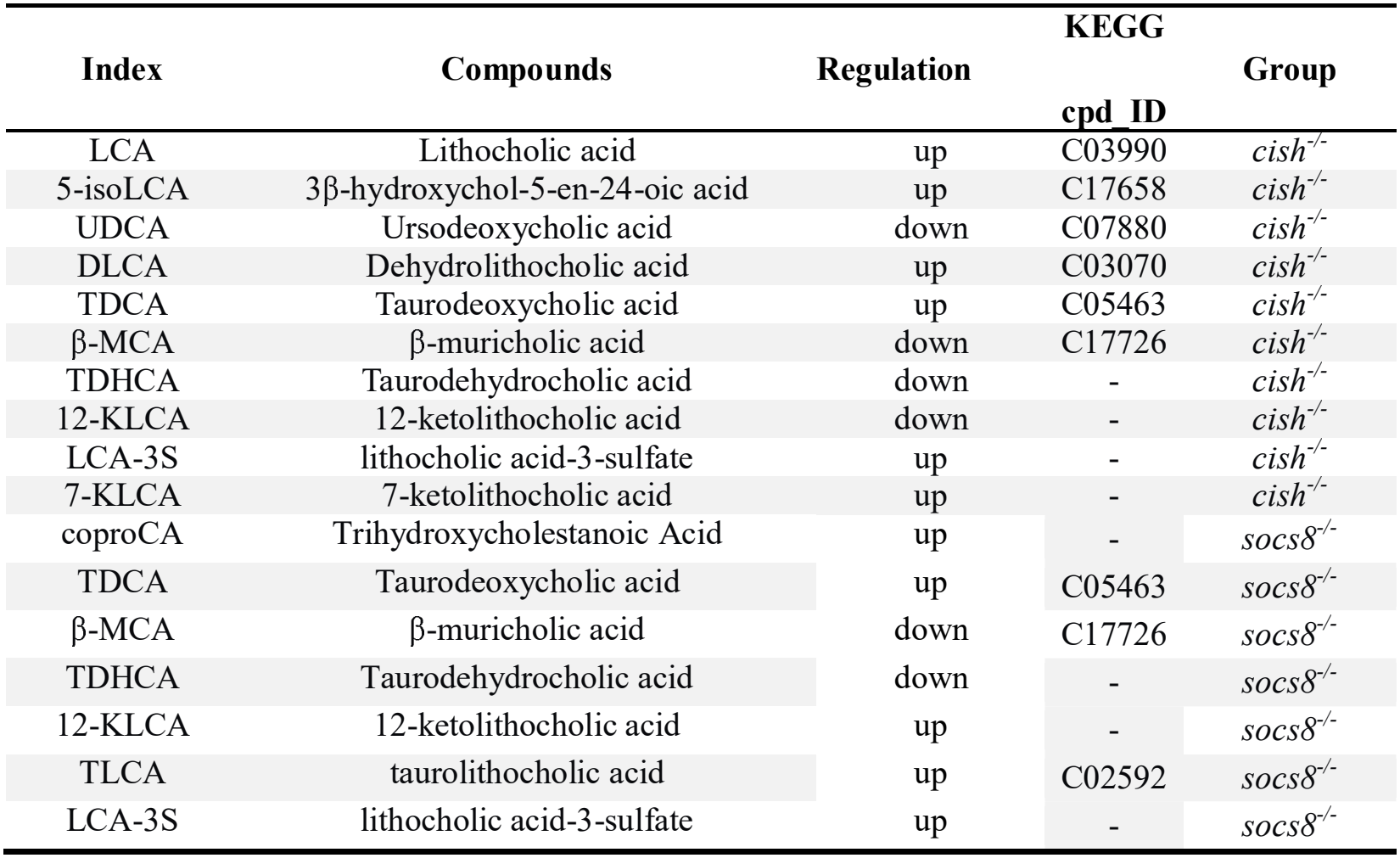
Nominally differentially abundant bile acids in 3mo *cish^−/−^* and *socs8^−/−^* zebrafish.

| **Index** | **Compounds** | **Regulation** | **KEGG cpd_ID** | **Group** |
|---|---|---|---|---|
| LCA | Lithocholic acid | up | C03990 | *cish<sup>-/-</sup>* |
| 5-isoLCA | 3β-hydroxychol-5-en-24-oic acid | up | C17658 | *cish<sup>-/-</sup>* |
| UDCA | Ursodeoxycholic acid | down | C07880 | *cish<sup>-/-</sup>* |
| DLCA | Dehydrolithocholic acid | up | C03070 | *cish<sup>-/-</sup>* |
| TDCA | Taurodeoxycholic acid | up | C05463 | *cish<sup>-/-</sup>* |
| β-MCA | β-muricholic acid | down | C17726 | *cish<sup>-/-</sup>* |
| TDHCA | Taurodehydrocholic acid | down | - | *cish<sup>-/-</sup>* |
| 12-KLCA | 12-ketolithocholic acid | down | - | *cish<sup>-/-</sup>* |
| LCA-3S | lithocholic acid-3-sulfate | up | - | *cish<sup>-/-</sup>* |
| 7-KLCA | 7-ketolithocholic acid | up | - | *cish<sup>-/-</sup>* |
| coproCA | Trihydroxycholestanoic Acid | up | - | *socs8<sup>-/-</sup>* |
| TDCA | Taurodeoxycholic acid | up | C05463 | *socs8<sup>-/-</sup>* |
| β-MCA | β-muricholic acid | down | C17726 | *socs8<sup>-/-</sup>* |
| TDHCA | Taurodehydrocholic acid | down | - | *socs8<sup>-/-</sup>* |
| 12-KLCA | 12-ketolithocholic acid | up | - | *socs8<sup>-/-</sup>* |
| TLCA | taurolithocholic acid | up | C02592 | *socs8<sup>-/-</sup>* |
| LCA-3S | lithocholic acid-3-sulfate | up | - | *socs8<sup>-/-</sup>* |

### 3.2 Structural differences between CISH and SOCS8 SH2 domains and predicted STAT5 pY698 binding

Structural alignment showed high overall similarity between zebrafish CISH and SOCS8, with a full-length RMSD of 0.550 Å and an SH2-domain RMSD of 0.320 Å. Differences were observed around the predicted phosphotyrosine-binding pocket. SOCS8 contained Cys114 in the EF loop, whereas CISH contained Cys158 in the BG loop. Residues 103–106 were Arg103-Gln104-Cys105-Arg106 in CISH and Asp103-Ser104-Gly105-Arg106 in SOCS8 (Fig. 1B, a–b).

In the selected CISH–STAT5 pY698 docking model, Gln104 was positioned 2.59 and 3.87 Å from phosphate-group atoms, whereas Arg103–phosphate distances ranged from 4.5 to 5.7 Å. The HADDOCK electrostatic-energy component for the selected CISH complex was −211.3 kcal/mol. In the selected SOCS8 configuration, the phosphate group was ≥8.2 Å from the examined polar pocket residues, and the van der Waals component was −31.3 kcal/mol. The two complexes produced HADDOCK scores of −50.3 and −53.0 and PRODIGY-predicted dissociation constants of 0.25 and 2.2 μM following computational PTR-to-Tyr substitution (Fig. 1B, c).

### 3.3 Establishment of the *cish* knockout zebrafish line

The *cish^-/-^* line carried a 5-bp deletion in exon 2 (Fig. 2A, a), which was confirmed by Sanger sequencing (Fig. S1). The deletion produced a frameshift and premature termination codon, with a predicted translation product of 39 amino acids (Fig. 2A, b). PCR genotyping generated a 141-bp product for the mutant allele compared with a 146-bp product for WT (Fig. S1). This allele is therefore regarded as a predicted loss-of-function allele.

**Figure 2.**
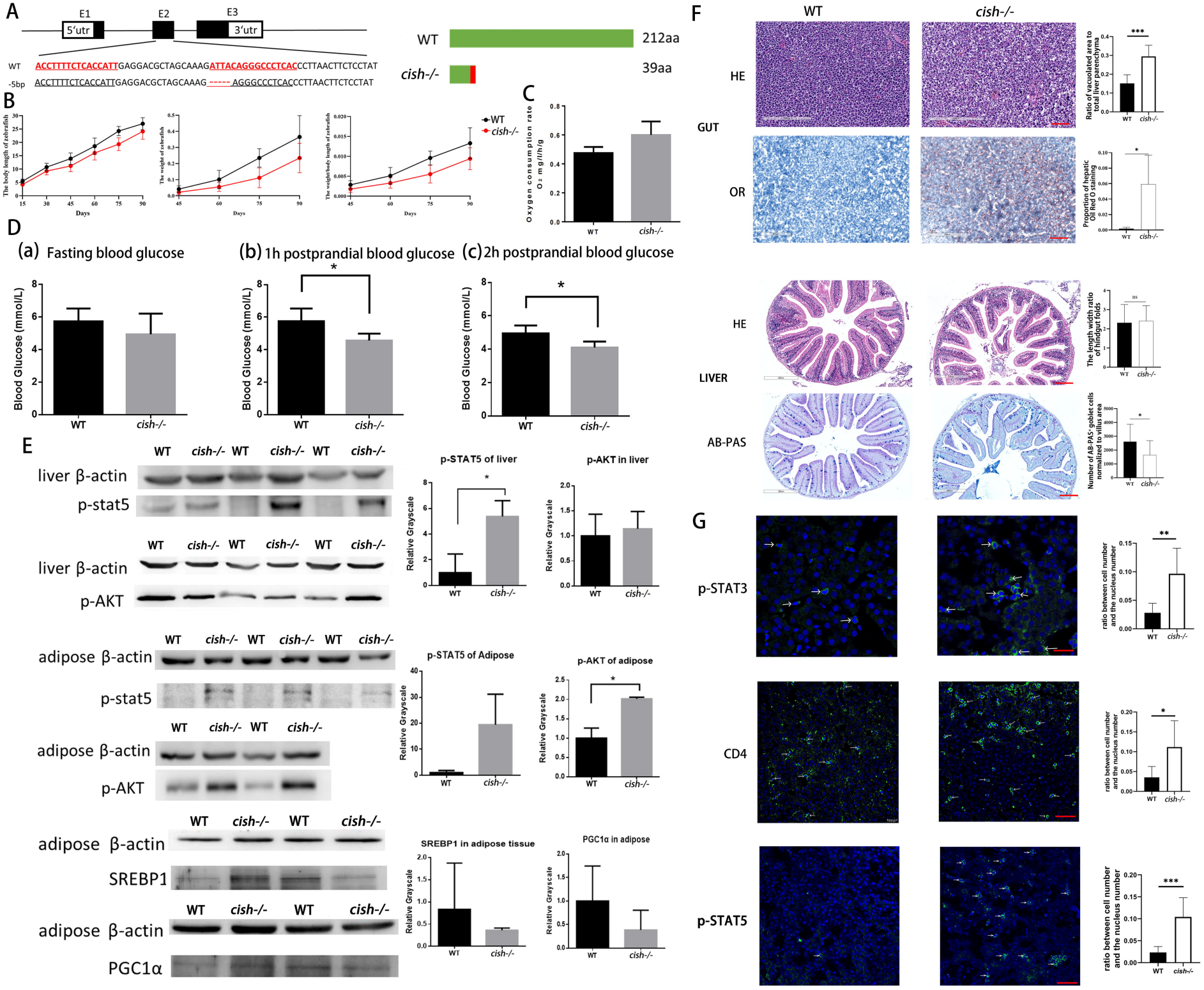
cish knockout impairs zebrafish growth and metabolic homeostasis and activates JAK–STAT signaling in liver and adipose tissue. (A) The cish knockout allele. (a) Schematic of the cish locus (exons E1–E3) showing the left and right TALEN arms (red) and the 5-bp deletion (dashed lines). (b) Predicted translation products: WT CISH (212 aa) and the cish−/− frameshifted product (39 aa); green, residues retained; red, frameshifted residues. Sanger sequencing confirmation and PCR genotyping are shown in Fig. S1. (B) Growth trajectories of WT and cish−/− zebrafish: body length, body weight and length-to-weight ratio over 15–90 dpf (see Fig. S2). (C) Mass-specific oxygen consumption of 5-month-old WT and cish−/− zebrafish following a 5-day fasting period. (D) Blood glucose concentrations: (a) fasting, (b) 1 h postprandial, (c) 2 h postprandial. (E) Western blot analysis of liver and adipose tissues for pSTAT5, pAKT, SREBP1 and PGC1α, with corresponding quantifications; band intensities were quantified with ImageJ. (F) Histopathological analysis: representative liver sections stained with H&E or Oil Red O (OR), with quantification of the relative hepatic lipid area and Oil Red O-positive area; representative hindgut cross-sections stained with HE (upper panels) and Alcian Blue/Periodic Acid–Schiff (AB-PAS, lower panels), with quantification of the villus length-to-width ratio and of the number of AB-PAS-positive goblet cells normalized to villus area. (G) Immunofluorescence (IF) of pSTAT3, CD4 and pSTAT5 in liver tissues, with quantified signal intensities. All charts display means ± standard deviations. Statistical significance is denoted as *p < 0.05, **p < 0.01, ***p < 0.001 and ****p < 0.0001; ns indicates no significant difference.

### 3.4 Effects of CISH deficiency on growth and oxygen consumption

Body length, body weight, and length-to-weight ratio were lower in *cish*^−/−^ zebrafish than in WT zebrafish across the measured time points during the feeding period (Fig. 2B; Fig. S2). Following fasting, *cish*^−/−^ zebrafish showed significantly higher mass-specific oxygen consumption than WT fish during the final 6-h measurement (Fig. 2C).

### 3.5 Effects of CISH deficiency on postprandial blood glucose and signaling proteins

Fasting blood glucose did not differ significantly between *cish*^−/−^ and WT zebrafish (Fig. 2D, a). However, blood glucose concentrations were significantly lower in *cish*^−/−^ fish at 1 and 2 h after feeding (Fig. 2D, b–c).

Hepatic p-STAT5 levels were significantly elevated in *cish*^−/−^ fish compared with WT, whereas p-AKT levels remained comparable between groups (Fig. 2E). In adipose tissue, p-STAT5 showed a marked increase accompanied by considerable inter-individual variability, while p-AKT was significantly elevated. In contrast, the protein levels of SREBP1 and PGC1α were reduced in *cish*^−/−^ adipose tissue (Fig. 2E).

### 3.6 Intestinal and hepatic histological characteristics of *cish*^−/−^ zebrafish

Hepatic cytoplasmic vacuolation and Oil Red O-positive lipid accumulation were greater in *cish*^−/−^ zebrafish than in WT controls (Fig. 2F). Hepatic pSTAT3-, CD4-, and pSTAT5-associated fluorescence signals were also stronger in *cish^−/−^*fish (Fig. 2G).

Intestinal folds exhibited comparable morphology between *cish*^−/−^ and WT zebrafish, with no significant difference in the villus length-to-width ratio. However, *cish*^−/−^ intestine showed a marked reduction in AB-PAS-positive goblet cells, accompanied by a significant decrease in goblet cell density normalized to villus area (Fig. 2F).

### 3.7 CISH deficiency alters intestinal microbial community composition

A total of 205 ASVs were shared between *cish^−/−^* and WT fish, while 714 ASVs were unique to *cish^−/−^* and 611 were unique to WT (Fig. 3A; Table S7).

**Figure 3.**
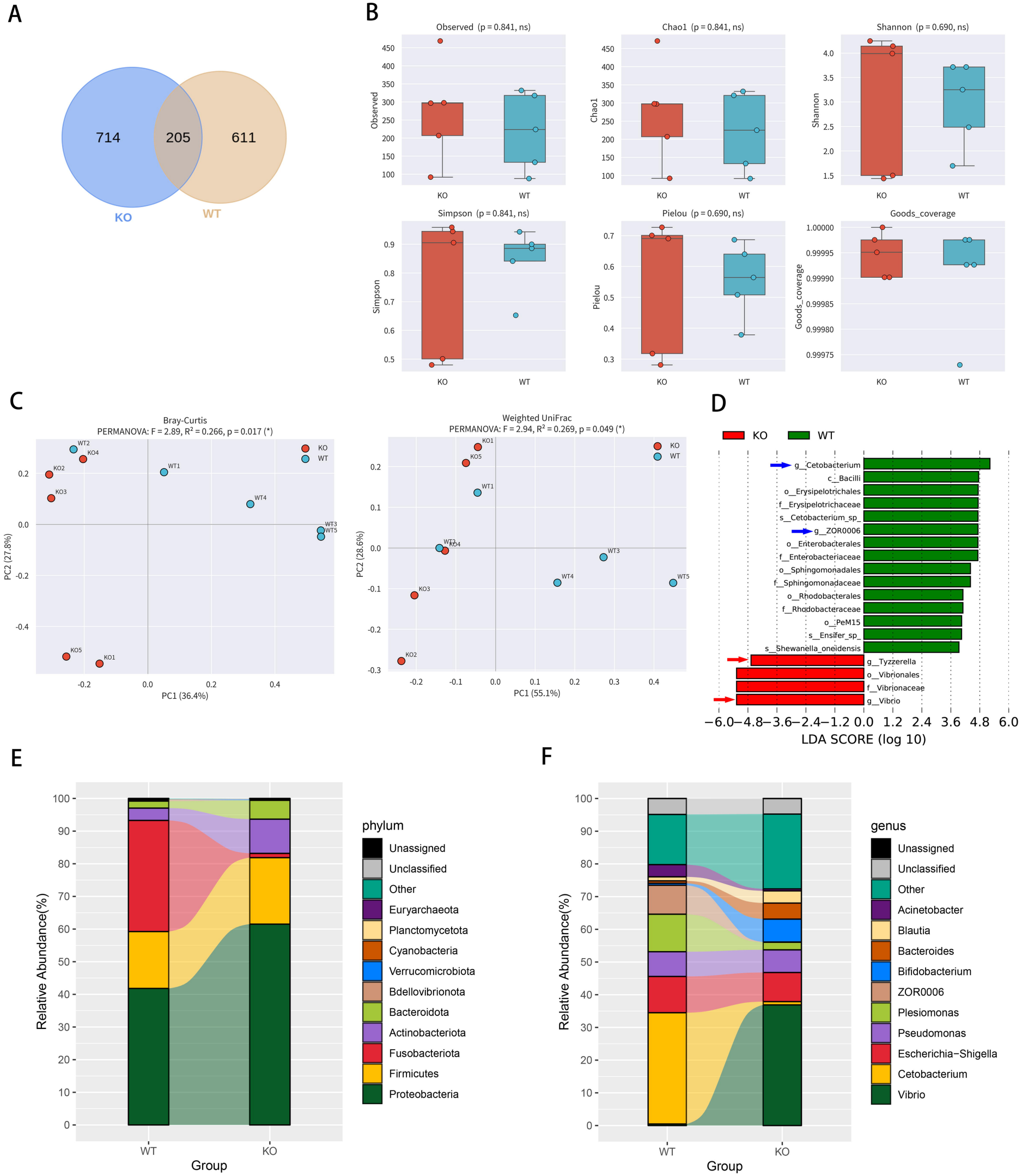
Intestinal microbial community structure and composition differ between *cish^−/−^* and WT zebrafish (n = 4 biological samples per genotype). (A) Venn diagram showing 714 ASVs unique to *cish^−/−^*, 611 unique to WT and 205 shared ASVs. (B) Alpha-diversity indices (observed ASVs, Chao1, Shannon, Simpson, Pielou’s evenness and Good’s coverage). (C) Principal coordinate analysis based on Bray–Curtis and weighted UniFrac distances, with PERMANOVA statistics for genotype-associated separation. (D) LEfSe analysis identifying differentially abundant bacterial taxa (Table S7). Relative abundances of bacterial taxa at the phylum (E) and genus (F) levels. Shared and genotype-specific ASVs and beta-diversity comparisons are also presented in Fig. S3.

No significant differences were detected in observed ASVs, Chao1, Shannon, Simpson, Pielou evenness, or Good’s coverage between the two groups (Fig. 3B). Bray–Curtis-based PCoA showed a significant difference in microbial community composition between genotypes (PERMANOVA: R² = 0.266, *p* = 0.017). Weighted UniFrac analysis also showed a significant genotype-associated difference (PERMANOVA: R² = 0.269, *p* = 0.049; Fig. 3C).

LEfSe analysis identified differential bacterial taxa between the groups (Fig. 3D; Table S7). *Vibrio*, Vibrionales, and *Tyzzerella* were more abundant in *cish*^−/−^ fish, whereas *Cetobacterium*, Bacilli, Erysipelotrichales, Enterobacterales, and Sphingomonadales were more abundant in WT fish. At the phylum level, Proteobacteria had a higher relative abundance in *cish*^−/−^ fish, whereas Fusobacteriota had a higher relative abundance in WT fish (Fig. 3E). The Firmicutes/Bacteroidota ratio was 3.530 in *cish*^−/−^ and 8.129 in WT. At the genus level, *Cetobacterium* was less abundant and *Vibrio* was more abundant in *cish*^−/−^ fish (Fig. 3F; Table S7). PICRUSt-based functional prediction further indicated enrichment of signaling- and cellular-process-related protein families and digestive-system pathways in *cish*^−/−^ fish, whereas cofactor/vitamin and terpenoid/polyketide metabolism were relatively more abundant in WT fish (Fig. S4).

### 3.8 Enriched intestinal and hepatic GO terms and KEGG pathways in *cish^-/-^* zebrafish

In the liver, KEGG enrichment analysis of DEGs between *cish*^−/−^ and WT zebrafish identified pathways including PPAR signaling, autophagy, porphyrin metabolism, efferocytosis, adipocytokine signaling, ECM–receptor interaction, insulin signaling, steroid biosynthesis, ascorbate and aldarate metabolism, FoxO signaling, mTOR signaling, arginine and proline metabolism, and p53 signaling (Fig. 4A, a; Table S2). GO enrichment included the lipid biosynthetic process (Fig. 4A, b; Table S2).

**Figure 4.**
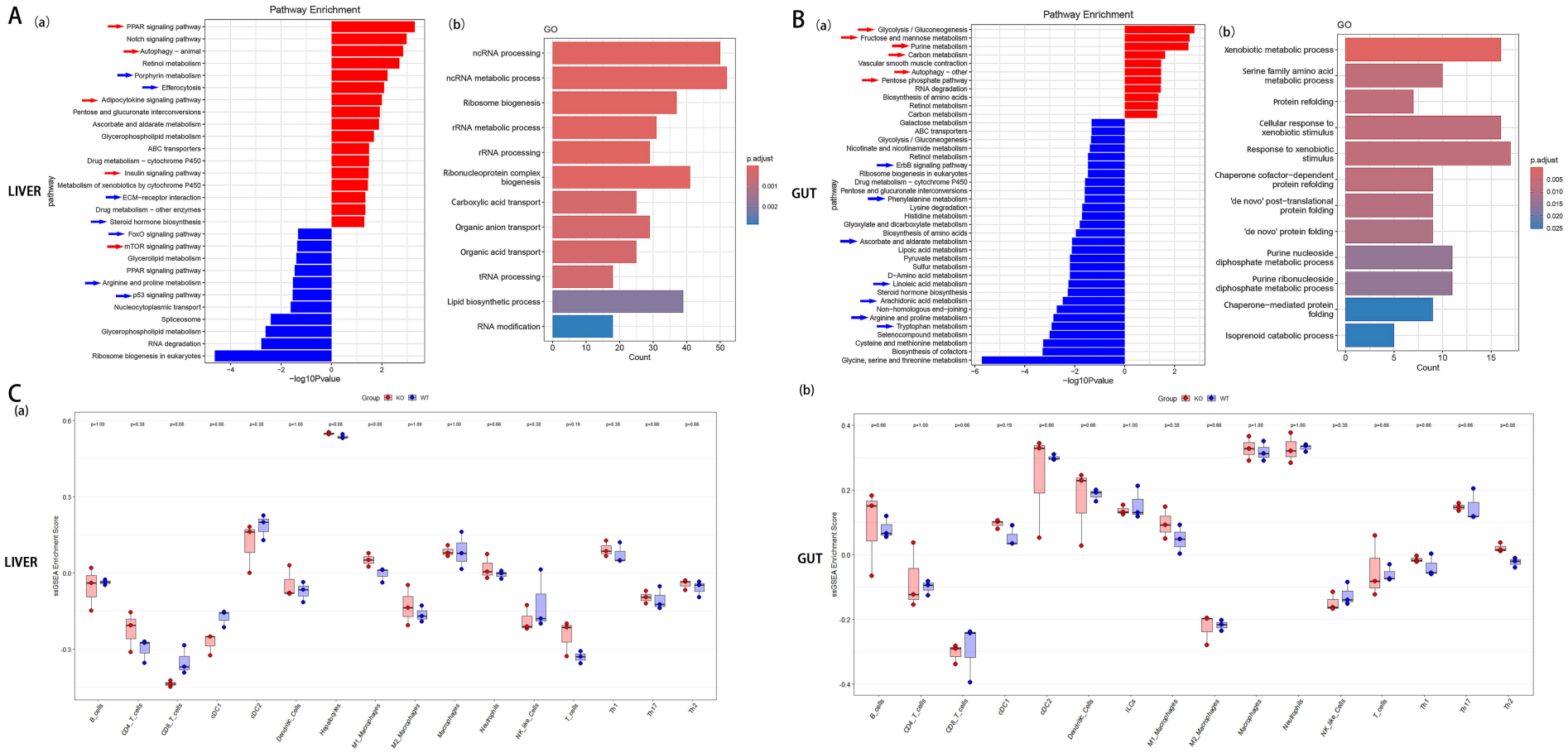
CISH deficiency remodels tissue-specific metabolic pathways and immune-cell-associated transcriptional signatures relative to WT. (A) Liver: (a) KEGG pathway enrichment of differentially expressed genes; (b) GO enrichment; (c) ssGSEA-derived enrichment scores of immune-cell signatures. (B) Intestine: (a) KEGG pathway enrichment; (b) GO enrichment; (c) immune-cell signature scores. Red arrows denote functions enriched in *cish^−/−^* fish and blue arrows functions enriched in WT fish. ssGSEA scores represent enrichment scores of immune-cell-associated gene signatures.

In the intestine, KEGG enrichment analysis identified glycolysis/gluconeogenesis, fructose and mannose metabolism, purine metabolism, autophagy, pentose phosphate pathway, ErbB signaling, pentose and glucuronate interconversions, phenylalanine metabolism, ascorbate and aldarate metabolism, linoleic acid metabolism, arachidonic acid metabolism, arginine and proline metabolism, and tryptophan metabolism among the enriched pathways (Fig. 4B, a; Table S3). Enriched GO terms included serine-family amino-acid metabolic process and protein refolding (Fig. 4B, b; Table S3). qPCR analysis of 16 selected genes showed a strong correspondence with transcriptomic fold-change measurements (R² = 0.94; Table S4).

### 3.9 Predicted lncRNA–miRNA–mRNA regulatory networks in *cish^-/-^*

Integrated analysis of lncRNA, miRNA, and mRNA expression profiles generated predicted regulatory networks containing 573 lncRNA nodes and 6,323 lncRNA–mRNA interactions in the liver, and 489 lncRNA nodes and 4,381 lncRNA–mRNA interactions in the intestine (Fig. 5A; Table S6). Most predicted lncRNA–mRNA pairs shared one miRNA. Expression-correlation analysis identified positively correlated lncRNA–mRNA pairs, and network topology analysis identified highly connected nodes.

**Figure 5.**
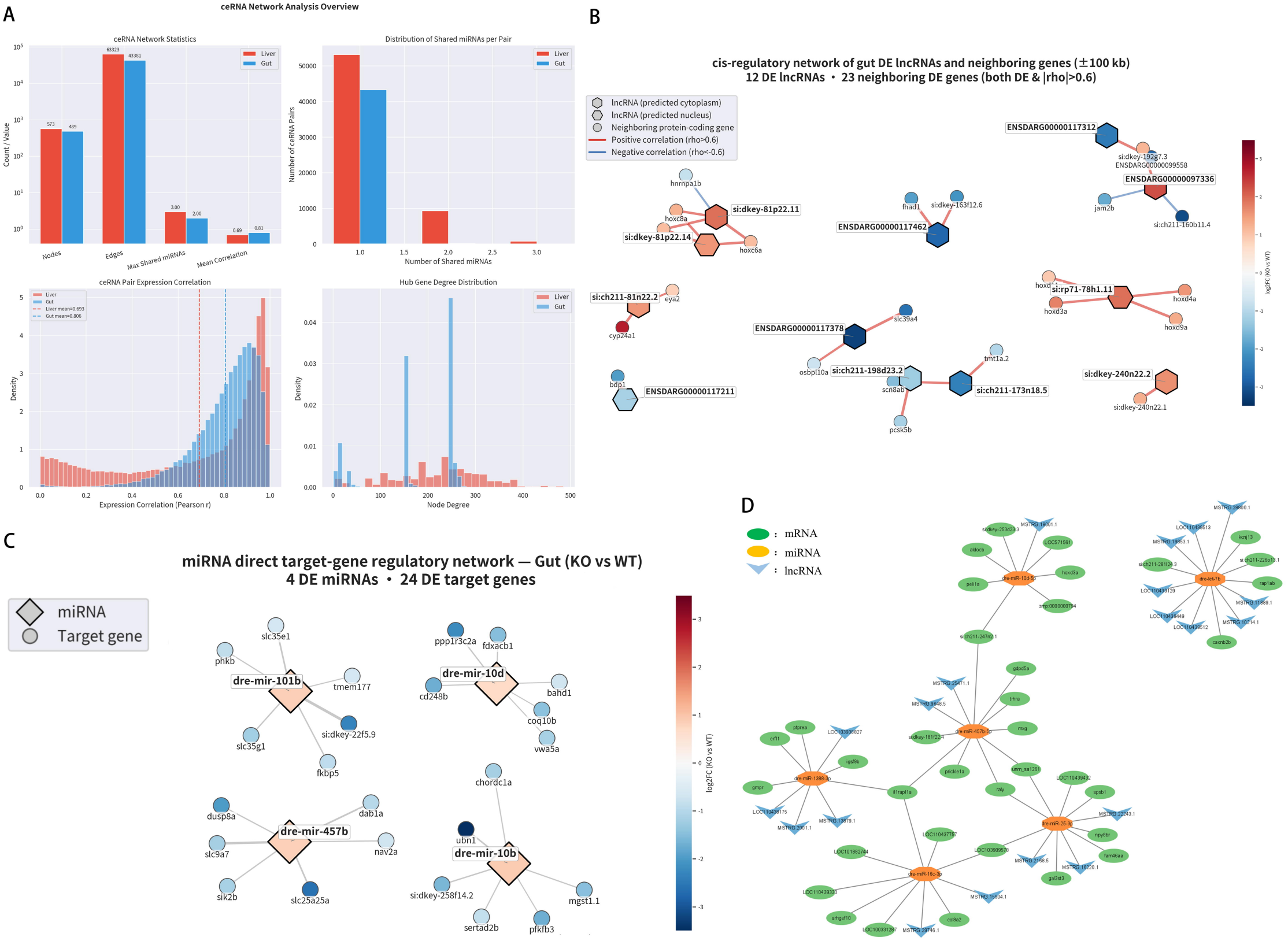
Predicted lncRNA–miRNA–mRNA regulatory networks in *cish^−/−^* zebrafish (exploratory, hypothesis-generating analysis). (A) Overview of predicted network characteristics in liver and intestine: total lncRNA and long non-coding RNA counts, ceRNA pair and miRNA correlation counts; distribution of shared miRNAs per lncRNA–mRNA pair; expression correlation between candidate ceRNA pairs; and hub-gene degree distribution. (B) Cis-regulatory network of differentially expressed lncRNAs and neighboring genes within ±100 kb in the intestine (12 differentially expressed lncRNAs and 23 neighboring genes); red and blue edges indicate positive and negative expression correlations, respectively. (C) Predicted miRNA target-gene networks in the intestine comprising four differentially expressed miRNAs and 24 target genes. (D) Integrated predicted lncRNA–miRNA–mRNA network in the intestine; orange nodes denote miRNAs, green nodes mRNAs and blue nodes lncRNAs. Edges indicate predicted interactions; no regulatory directionality is implied.

Analysis of differentially expressed lncRNAs and neighboring protein-coding genes located within 100 kb identified 12 differentially expressed lncRNAs and 23 neighboring differentially expressed genes in the intestine (Fig. 5B). Correlated neighboring pairs included genes from the *hox* family and pairs involving *slc39a4*, *scn8aa*, and *jam2b*.

Integration of differentially expressed miRNAs with predicted mRNA targets produced a network containing four differentially expressed miRNAs and 24 predicted target genes (Fig. 5C). The miRNAs included *dre-miR-101b*, *dre-miR-10d*, *dre-miR-457b*, and *dre-miR-10b*.

The integrated predicted lncRNA–miRNA–mRNA network comprised 36 mRNAs, 20 lncRNAs, and six miRNAs (Fig. 5D). Functional annotations associated with the miRNAs included immune regulation, ontogeny, aging, and metabolic processes. Predicted immune-associated mRNAs included *si:ch211-226o13.1*, *peli1a*, *il1rapl1a*, *igsf9b*, *zmp:0000000794*, and *ptprea*. Metabolism-associated transcripts included *aldocb* and *unm_sa1261*. *aldocb* was upregulated, whereas the other identified metabolism-associated genes were downregulated (Table S6).

### 3.10 Comparative enrichment analysis of the liver and intestine between *cish*^−/−^ and *socs8*^−/−^ zebrafish

The liver exhibited distinct pathway-enrichment profiles between *cish*^−/−^ and *socs8*^−/−^ zebrafish. Pathways associated with the *socs8*^−/−^ group included fatty acid metabolism, biosynthesis of unsaturated fatty acids, galactose metabolism, retinol metabolism, the pentose phosphate pathway, insulin signaling, fatty acid elongation, and fructose and mannose metabolism. In contrast, pathways associated with the *cish*^−/−^ group included glycerophospholipid metabolism, endocytosis, pyruvate metabolism, arginine and proline metabolism, linoleic acid metabolism, and inositol phosphate metabolism (Fig. 6A, a; Table S2). GO terms associated with *socs8*^−/−^ included fatty acid biosynthetic and monocarboxylic acid biosynthetic processes, whereas those associated with *cish*^−/−^ included phosphatidylethanolamine metabolism, glycerophospholipid metabolism, and glycerolipid biosynthesis (Fig. 6A, b; Table S2).

**Figure 6.**
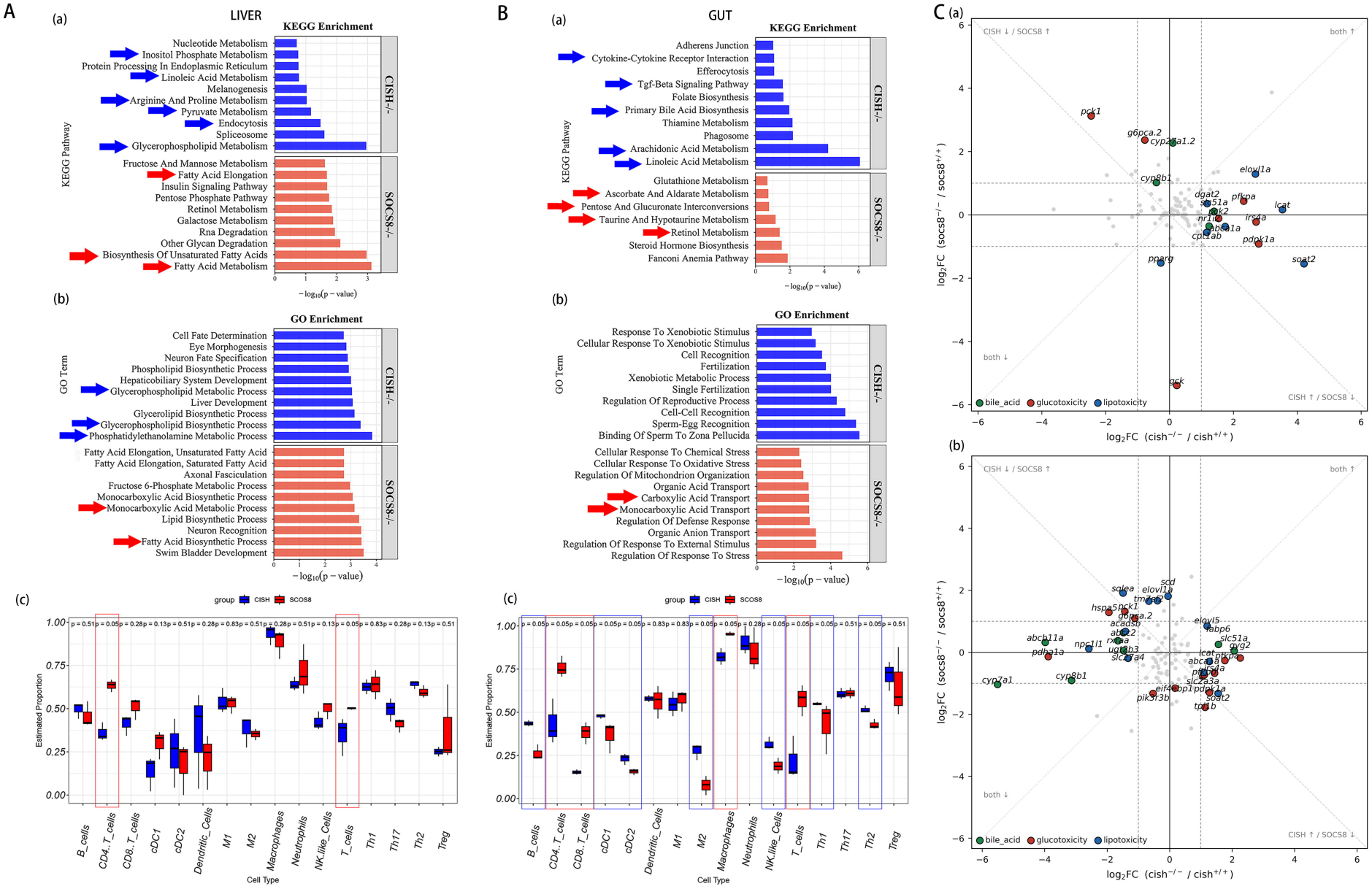
CISH and SOCS8 deficiencies produce distinct pathway-enrichment, GO, immune-cell-enrichment and gene-expression signatures. (A) Hepatic enriched KEGG pathways (a), GO terms (b) and estimated proportions of immune-cell populations inferred from transcriptomic profiles (c). (B) Intestinal enriched KEGG pathways (a), GO terms (b) and estimated immune-cell populations (c). Red arrows and labels denote *socs8^−/−^* and blue arrows and labels denote *cish^−/−^*. (C) Comparative analysis of hepatic (a) and intestinal (b) transcriptional signatures between *cish^−/−^* and *socs8^−/−^*. Each dot represents an individual gene; colored dots indicate genes associated with bile-acid metabolism (green), glucotoxicity-related pathways (red) and lipotoxicity-related pathways (blue). Significantly enriched pathways and differentially regulated genes were identified using adjusted p-values < 0.05.

In the intestine, pathways associated with *socs8*^−/−^ included retinol metabolism, taurine and hypotaurine metabolism, ascorbate and aldarate metabolism, and pentose and glucuronate interconversions. Conversely, pathways associated with *cish*^−/−^ included cytokine–cytokine receptor interaction, TGF-beta signaling, primary bile-acid biosynthesis, arachidonic acid metabolism, and oleic acid metabolism (Fig. 6B, a; Table S3). GO terms associated with *socs8*^−/−^ included bile acid and bile salt transport, carboxylic acid transport, and monocarboxylic acid transport (Fig. 6B, b; Table S3).

### 3.11 Differential immune-cell-associated transcriptional signatures between *cish*^−/−^ and *socs8*^−/−^ zebrafish

Immune-cell-associated transcriptional signature analysis showed differences between *cish*^−/−^ and *socs8*^−/−^ zebrafish (Fig. 6A, c and 6B, c). In the intestine, *cish*^−/−^ samples showed higher inferred signature scores for B cells, Th1-, Th2-, NK-like cells, cDC1, cDC2, and M2-like macrophages, whereas *socs8*^−/−^ samples showed higher signatures associated with CD4^+^ T cells, CD8^+^ T cells, and macrophages (Fig. 6B, c). In the liver, the *socs8*^−/−^ group showed a higher CD4^+^ T-cell-associated transcriptional signature (Fig. 6A, c).

### 3.12 CISH and SOCS8 deficiency are associated with distinct metabolic gene-expression patterns

In the liver, *cish* deficiency was associated with increased expression of *soat2* (+4.21), *lcat* (+3.54), *abca1a* (+1.74), *elovl1a* (+2.69), *dgat2* (+1.18), *irs4a* (+2.71), and *pdpk1a* (+2.79). In the *socs8*^−/−^ liver, *gck* showed reduced expression (−5.39), whereas *pck1* (+3.13), *g6pca.2* (+2.36), and *npc1l1* (+0.80) showed increased expression (Fig. 6C, a).

In the intestine, *cish* deficiency was associated with reduced expression of *cyp7a1* (log_2_ FC = −5.51), *cyp8b1* (−3.14), *abcb11a* (−3.98), *abcc2* (−1.48), *ugt2b3* (−1.47), *pck1* (−1.44), *hspa5* (−1.94), and *g6pca.2* (−1.12), and increased expression of *slc51a* (+2.06), *fabp6* (+1.56), *gyg2* (+2.26), *slc2a3a* (+1.06), and *pfkpa* (+1.77) (Fig. 6C, b).In the *socs8*^−/−^ intestine, *tpi1b* (−1.77), *eif4ebp1* (−1.16), *pik3r3b* (−1.33), and *slc2a3a* (−0.77) showed lower expression, whereas *scd* (+1.81), *elovl1a* (+1.66), and *tm7sf2* (+1.65) showed higher expression (Fig. 6C, b).

### 3.13 CISH and SOCS8 deficiency are associated with distinct bile-acid profiles

Intestinal bile-acid community profiles differed among WT, *cish*^−/−^, and *socs8*^−/−^ zebrafish. Venn analysis revealed distinct microbial features among the three genotypes (Fig. S5A), while PCA showed separation between WT and mutant groups, with different distribution patterns for *cish*^−/−^ and *socs8*^−/−^ samples (Fig. S5B). OPLS-DA further showed discrimination among the three genotypes (Fig. S5C). Because supervised class separation was not cross-validated at the level of individual metabolites, model separation was not used as statistical evidence for specific bile acids.

Bile-acid profiles also differed between the mutant and WT groups (Fig. 7A, a–b; Table S8). In *cish*^−/−^ zebrafish, LCA (log_2_ FC = +1.18, p = 0.0071), DLCA (+2.07, *p* = 0.0126), and 7-KLCA (+3.11, *p* = 0.0031) were elevated, whereas UDCA (−1.03, *p* = 0.0426) and β-MCA (−2.58, *p* = 0.0310) were reduced. LCA-3S was detected in *cish*^−/−^ samples but not in WT samples (nominal *p* = 0.0060). However, none of these differences remained significant after FDR correction.

**Figure 7.**
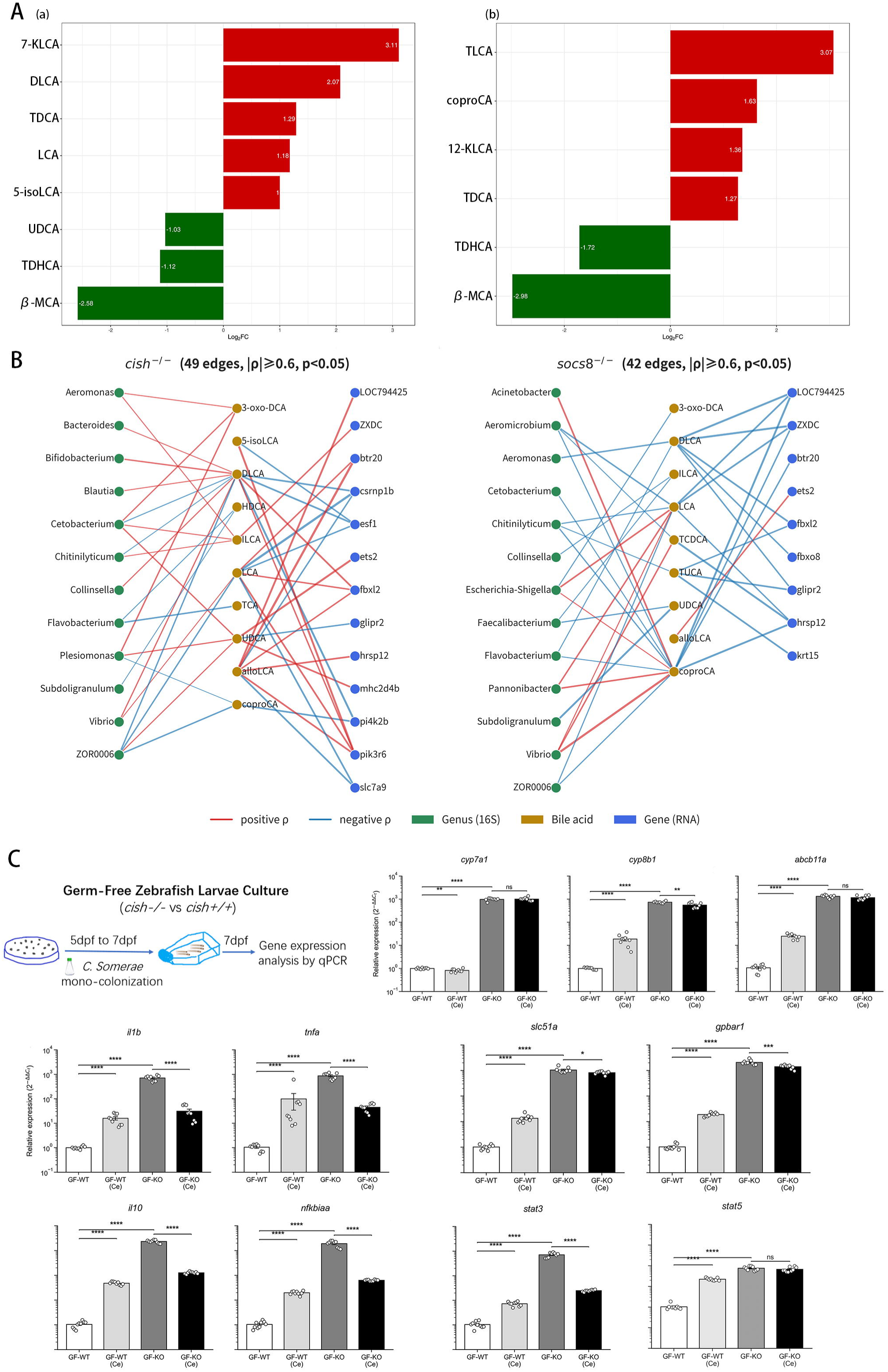
Altered bile-acid profiles, microbial association networks and genotype-dependent transcriptional responses to *Cetobacterium somerae* colonization. (A) Differences in bile-acid abundance measured in pooled intestinal and liver tissues from (a) *cish^−/−^* and (b) *socs8^−/−^* zebrafish relative to WT (n = 6 biological samples per genotype). Red and green bars indicate increased and decreased abundance, respectively, expressed as log_2_ fold changes; bile acids were selected using |log2FC| ≥ 1 and nominal *p* < 0.05. None of the differences between *cish^−/−^* and WT remained significant after false discovery rate (FDR) correction, whereas coproCA and TLCA remained significant in *socs8^−/−^* fish (FDR = 0.034). Venn analysis, PCA and OPLS-DA of bile-acid profiles are shown in Fig. S5. (B) Spearman correlation networks integrating intestinal microbial genera, bile-acid measurements and intestinal gene-expression data in (a) *cish^−/−^* (49 edges) and (b) *socs8^−/−^* (42 edges) zebrafish (|ρ| ≥ 0.6, nominal *p* < 0.05). Nodes represent microbial genera (green), bile acids (yellow) and genes (blue); red and blue edges indicate positive and negative correlations. These associations do not establish causal relationships; a comparison of correlation patterns is shown in Fig. S6. (C) Transcriptional responses to *C. somerae* mono-colonization in germ-free (GF) zebrafish larvae: schematic of the experimental design (5–10 dpf; mono-colonization at 5 dpf; gene-expression analysis by qRT-PCR at 7 dpf) and relative expression of mx, bile-acid-related genes (*cyp7a1*, *cyp8b1*, *abcb11a* and *slc51a*) and inflammation-related genes (*il1b*, *tnfa*, *il10*, *nfkbiaa*, *stat3* and *stat5*) in GF-WT, GF-*cish^−/−^* and *C. somerae*-colonized larvae. Glycolysis-related genes are presented in Fig. S7.

In *socs8*^−/−^ zebrafish, coproCA (log_2_ FC = +1.63, *p* = 0.0041) and TLCA (+3.07, *p* = 0.0032) were elevated, whereas β-MCA was reduced (−2.98, *p* = 0.0262). LCA-3S also showed a nominal difference (*p* = 0.0260). Notably, coproCA and TLCA remained significantly different after FDR correction (FDR = 0.0340 for each; Table S8).

### 3.14 Multi-omics correlation analysis

The exploratory *cish*^−/−^ multi-omics association network contained 49 retained genus–bile acid and gene–bile acid associations, compared with 42 associations in the reported *socs8*^−/−^ network (Fig. 7B). These networks included associations involving bacterial genera such as *Cetobacterium* and *Vibrio*, bile-acid metabolites, and metabolic genes including *cyp7a1*, *cyp8b1.2*, and nuclear-receptor-associated genes.

Comparisons between the CISH- and SOCS8-associated datasets revealed differences in the distribution of retained correlations, including associations detected exclusively in either dataset and associations shared between datasets (Fig. S6).

### 3.15 Effects of CISH deficiency and *C. somerae* colonization on immunometabolic gene expression

The expression of genes associated with bile-acid metabolism, inflammatory signaling, and glucose metabolism was examined. The result shows that in germ-free *cish*^−/−^ larvae (GF-KO), CISH deficiency markedly upregulated bile-acid synthesis, transport, and signaling genes (*cyp7a1*, *cyp8b1*, *abcb11a*, *slc51a*, and *gpbar1*), alongside inflammatory and cytokine-associated genes (*il1b*, *tnfa*, *il10*, *nfkbiaa*, *stat3*, and *stat5*).

In detail, *cyp7a1*, *cyp8b1*, *abcb11a*, *slc51a*, and *gpbar1* were upregulated in GF-KO (*p* < 0.0001; Fig. 7C), compared to GF-WT, at 990-, 740-, 1,330-, 1,050-, and 2,080-fold, respectively. Following *C. somerae* colonization, WT larvae showed significant increases in *cyp8b1*, *abcb11a*, *slc51a*, and *gpbar1* expression, ranging from approximately 14- to 25-fold relative to GF-WT controls (*p* < 0.0001), whereas *cyp7a1* expression was slightly reduced (*p* < 0.01). In colonized *cish*^−/−^ larvae, *C. somerae* did not further increase the expression of bile-acid-related genes. Instead, *cyp8b1*, *slc51a*, and *gpbar1* expression decreased significantly relative to *C. somerae* colonized GF-KO controls (*p* < 0.05, *p* < 0.05, and *p* < 0.001, respectively). Meanwhile, for inflammatory genes, *il1b*, *tnfa*, *il10*, and *nfkbiaa* were significantly upregulated in GF-KO compared with GF-WT (*p* < 0.0001). Further colonization significantly increased the expression of *il1b*, *tnfa*, *il10*, and *nfkbiaa* in WT larvae (*p* < 0.0001). Conversely, *il1b*, *tnfa*, *il10*, and *nfkbiaa* were significantly suppressed in colonized *cish*^−/−^ larvae compared with GF-KO controls (*p* < 0.0001), though the expression remained higher than in GF-WT larvae. Similarly, *stat3* expression increased 710-fold in GF-KO larvae and 7-fold in colonized WT larvae (compared to GF-WT controls, *p* < 0.0001). *stat3* expression in colonized *cish*^−/−^ larvae was significantly reduced, relative to GF-KO controls (*p* < 0.0001). Upregulated *stat5* was revealed as 22-fold in colonized WT larvae and 76-fold in GF-KO larvae (compared to GF-WT controls, *p* < 0.0001). No significant change in *stat5* expression was detected in colonized *cish*^−/−^ larvae, compared to GF-KO.

Glycolysis-related genes were revealed with the most expression changes in colonized GF-KO larvae. Expression of *pfkpa*, *pfkpb*, and *slc2a3a* increased 7- to 14-fold in colonized WT larvae and 8- to 57-fold in GF-KO larvae relative to GF-WT controls (*p* < 0.0001). In colonized *cish*^−/−^ larvae, glycolysis-related genes upregulated 915- to 1,220-fold (compared to GF-WT controls, *p* < 0.0001; Fig. S7). Additional, as the internal control for the mono-colonization, the interferon-responsive gene *mx* (Fig. S7) was revealed with few fluctuations, just upregulated 1.9-fold in colonized WT larvae (*p* < 0.05) and 2.7-fold in GF-KO larvae (*p* < 0.01).

## 4. Discussion

CISH is a negative regulator of cytokine signaling, but its contribution to vertebrate immunometabolic regulation remains incompletely understood. In zebrafish, *cish* deficiency was associated with reduced growth, altered postprandial glycemia, increased mass-specific oxygen consumption and tissue-dependent STAT5 phosphorylation, together with metabolic and immune-related transcriptional changes, differences in intestinal microbial composition and nominal bile-acid alterations. Germ-free and *Cetobacterium somerae* experiments identified genotype-dependent transcriptional responses, and comparison with *socs8* mutants revealed distinguishable signatures. These findings support a role for CISH in immunometabolic regulation along the gut–liver axis, although the mechanisms remain unresolved.

### 4.1 Structural and physiological consequences of CISH deficiency

Teleost CISH and SOCS8 formed distinct phylogenetic groups despite 51.3% amino-acid identity, consistent with divergence after gene duplication (Glasauer and Neuhauss, 2014; Wang et al., 2011). Both retain an SH2 domain, whereas differences around the predicted phosphotyrosine-binding pocket and the EF and BG loops may influence substrate recognition (Liau et al., 2018; Linossi et al., 2013; Liu et al., 2019), and the distinct loop cysteines may confer different redox sensitivity (Dustin et al., 2020). Docking used predefined restraints and affinity was estimated after replacing phosphotyrosine with tyrosine, so these results are hypotheses for binding and mutagenesis studies, not evidence of differential STAT5 recognition.

Increased hepatic and adipose STAT5 phosphorylation is consistent with reduced CISH-mediated negative feedback, because STAT5 activation can induce CISH expression (Matsumoto et al., 1997; Yoshimura et al., 2007). The tissue dependence suggests that consequences vary among organs. Elevated adipose AKT phosphorylation, reduced SREBP1 and PGC1α, lower postprandial glycemia and higher oxygen consumption indicate altered metabolic regulation. Similar metabolic changes have been reported after CISH deletion in human natural killer cells (Zhu et al., 2020), and CISH influences metabolism in mammals (Naser et al., 2022), although contexts and phenotypes differ. Lower postprandial glycemia does not establish improved insulin sensitivity, and increased oxygen consumption does not identify the responsible tissues. Metabolic measurements and genetic rescue are needed.

### 4.2 Hepatic and intestinal immunometabolic responses

Hepatic lipid accumulation was accompanied by enrichment of lipid metabolism, PPAR, insulin, FoxO, mTOR and autophagy pathways, which contribute to nutrient sensing and lipid homeostasis (Khambu et al., 2018). Pathway enrichment does not demonstrate functional activation, and stronger pSTAT3, pSTAT5 and CD4 fluorescence, which was not normalized to cell number, does not establish immune infiltration or inflammatory liver disease.

In the intestine, changes in glycolysis, the pentose phosphate pathway and carbohydrate metabolism may relate to cellular energy and immune demands (Ganeshan and Chawla, 2014), and altered Toll-like receptor and C-type lectin signaling suggests differences in microbial recognition pathways. Reduced goblet-cell density may reflect changes in the mucus-producing compartment, but mucus secretion and permeability were not measured. Immune-cell signatures showed trends without significant differences between genotypes and cannot establish altered cell abundance. Predicted lncRNA–miRNA–mRNA networks nominated candidates linked to epithelial transport (*scn8aa*, *slc39a4*, *jam2b*), inflammatory signaling (*peli1a*, *il1rapl1a*, *igsf9b*, *ptprea*) and glycolysis (*aldocb*). Regulatory RNAs participate in immune signaling (Chen et al., 2017; O’Connell et al., 2010), but these networks are computational and unvalidated.

### 4.3 Intestinal microbiota and bile-acid metabolism

Mutants had lower *Cetobacterium* and higher *Vibrio* and Proteobacteria, with altered community composition but unchanged alpha diversity. *Cetobacterium* is a common teleost commensal associated with fermentative metabolism and vitamin B production (Ramirez et al., 2018) and linked to host glucose regulation and immunity (Liang et al., 2024; Wang et al., 2021). Taxonomic profiles do not demonstrate metabolic activity, and increased *Vibrio* does not establish pathogenic strains. The differences may reflect altered host physiology, microbial influence on the host, or both.

Intestinal microorganisms transform bile acids and thereby influence host metabolic and immune signaling (Funabashi et al., 2020; Ridlon et al., 2006; Wahlstrom et al., 2016). Metabolomics identified nominal increases in lithocholic acid, dehydrolithocholic acid and 7-ketolithocholic acid (7-KLCA), reductions in ursodeoxycholic acid and β-muricholic acid, and lithocholic acid 3-sulfate (LCA-3S) only in mutants. None survived false-discovery-rate correction, so they are exploratory. 7-KLCA has been implicated in macrophage-associated TGR5 signaling in another disease model (Chen et al., 2026), and LCA-3S and related derivatives have been reported to influence T helper 17 differentiation, including through RORγt (Hang et al., 2019). These reports offer context but do not establish corresponding effects in zebrafish, where receptor activity, macrophage function and T helper 17 differentiation were not examined. Nominal correlations among microbial genera, bile acids and metabolic genes, including *Cetobacterium*, *Vibrio*, *cyp7a1* and *cyp8b1.2*, paired pooled gut–liver bile acids with intestinal transcripts and therefore provide hypotheses, not evidence of direct interaction or causality.

### 4.4 Enterohepatic signaling and germ-free responses

FXR and TGR5 participate in metabolic and inflammatory regulation, and the microbiota can influence bile-acid composition and signaling (Sayin et al., 2013). Lower adult intestinal expression of *cyp7a1*, *cyp8b1*, *abcb11a* and *abcc2* and higher *slc51a* and *fabp6* suggest altered bile-acid-related transcription, but receptor activity and bile-acid flux were not measured, so altered enterohepatic feedback is not established.

In germ-free larvae, CISH deficiency was accompanied by higher expression of bile-acid genes (*cyp7a1*, *cyp8b1*, *abcb11a*, *slc51a*, *gpbar1*) and cytokine-associated genes (*il1b*, *tnfa*, *il10*, *nfkbiaa*, *stat3*, *stat5*) than in germ-free wild-type larvae, consistent with loss of CISH-mediated negative feedback (Croker et al., 2008). Higher *gpbar1* suggests a possible link between bile-acid sensing and inflammatory transcription (Cipriani et al., 2011; Ye et al., 2024). The higher larval expression of *cyp7a1*, *cyp8b1* and *abcb11a* contrasts with lower adult intestinal expression, which may reflect developmental stage, tissue composition or microbial conditions. Whole larvae and dissected adult intestine are not directly comparable.

### 4.5 Genotype-dependent responses to *C. somerae*

In wild-type larvae, *C. somerae* raised several bile-acid-related and inflammatory genes, overlapping with those elevated in germ-free mutants. In mutants, colonization was associated with lower expression of several of these transcripts relative to germ-free mutants. This indicates genotype-dependent responses without establishing a shared mechanism or restoration of normal regulation.

The largest differences were in *pfkpa*, *pfkpb* and *slc2a3a*, about 8- to 57-fold higher in germ-free mutants and about 915- to 1,220-fold higher in colonized mutants than in germ-free wild-type larvae. STAT3 signaling is one possible mechanism given its role in glycolytic regulation (Valle-Mendiola and Soto-Cruz, 2020), but STAT3 dependence and glycolytic flux were not assessed. No genotype × colonization interaction test was performed, so a synergistic effect is not established. Because adult mutants had less *Cetobacterium*, these larval experiments do not show that its reduction contributes to the adult phenotype.

### 4.6 Comparison with SOCS8 deficiency

In the liver, CISH deficiency was accompanied by changes in glycerophospholipid and pyruvate metabolism and in cholesterol-transport and lipid-synthesis genes (*soat2*, *lcat*, *abca1a*, *dgat2*), whereas SOCS8 deficiency involved fatty-acid metabolism and glucose-related genes (*pck1*, *g6pca.2*), consistent with earlier findings (Shan et al., 2023). Intestinal pathways also differed. Only coproCA and TLCA remained significant after correction, and only in SOCS8-deficient fish. These findings are compatible with overlapping but distinguishable functions after duplication (Wang et al., 2011), but they do not establish functional specialization. Separate housing of SOCS8-deficient fish may have influenced the comparison, and rescue, reciprocal expression and substrate-binding experiments are needed.

### 4.7 Limitations and conclusion

Sex was not recorded and sample sizes were small. Module associations, immune signatures and bile-acid differences were nominal, and the predicted networks and cross-omics correlations are exploratory. Bile acids came from pooled gut–liver tissue. There was no genetic rescue or independent allele, adult and whole-larva sampling differed, SOCS8-deficient fish were housed separately, and metabolic flux was not measured.

Overall, the findings support the role for zfCISH in immunometabolic regulation, with member-specific divergence (Fig. 8). CISH deficiency was accompanied by differences in growth, glucose handling, energy expenditure, cytokine-associated signaling, tissue-specific transcription and intestinal microbial composition, and the germ-free experiments identified genotype-dependent responses to *C. somerae*, particularly in glucose-metabolism genes. Parallelly, SOCS8 deficiency upregulated immune tolerance in gut but lipotoxicity in liver, via lipid related metabolism. These observations provide a foundation for investigating how CISH-dependent signaling relates to host metabolism and microbial responses.

**Figure 8.**
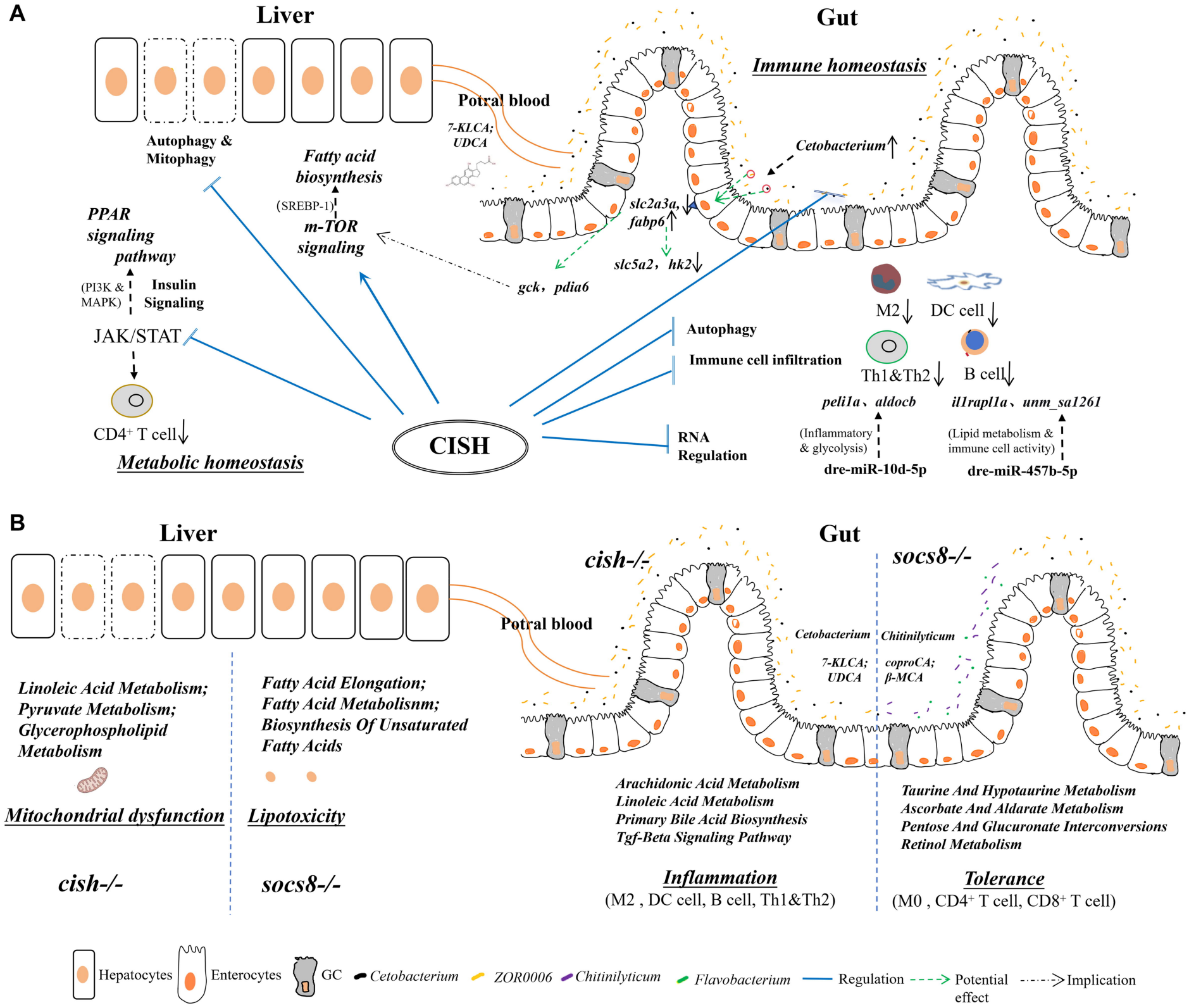
Hypothesized functional roles of zfCISH in maintaining the immunometabolic homeostasis in gut-liver axis. (A) CISH coordinates hepatic autophagy/mitophagy, fatty-acid biosynthesis, PPAR/insulin and JAK/STAT signaling with intestinal bile-acid–microbiota interactions and immune-cell regulation, thereby maintaining metabolic and immune homeostasis. (B) Loss of cish or socs8 leads to distinct phenotypes. *cish^-/-^* is associated with hepatic mitochondrial dysfunction and intestinal inflammation, mainly via the glucose metabolism, whereas *socs8^-/-^* is associated with hepatic lipotoxicity and intestinal immune tolerance, mainly via lipid related metabolism. These changes involve characteristic remodeling of bile-acid metabolism, microbiota, and macrophage/T-cell related processes. Blue arrows indicate regulation; green and gray dashed arrows denote potential effects and proposed implications, respectively.

## Data availability statement

The data presented in the study are deposited in the Genome Sequence Archive (GSA) database (http://gsa.big.ac.cn/index.jsp) with the submission ID subCRA049956 (for the transcriptomic data, the 16S rRNA gene sequencing data and the bile acid metabolome data) under the BioProject identifier PRJCA047017.

## Ethics statement

The Animal Research and Ethics Committees of the Institute of Hydrobiology, Chinese Academy of Sciences, reviewed and approved the animal study.

## Author contributions

Jialin Li: Writing – original draft, visualization, methodology, and data curation. Guangxin Wang: Writing – original draft, software, resources, methodology. Yuhang Liu: Writing – original draft, Investigation, Methodology. Deinyefa Godfree Igbiriki: Writing - review & editing, Data curation. Lei Zhang: Visualization. Jiuwu Yin: Visualization and Data curation. Jinping Duan: Investigation. Junheng Liu: Investigation. Yuhang Hu: Methodology, Visualization. Zhixian Qiao: Data curation, conceptualization. Yingyin Cheng: Resources, project administration. Wanting Zhang: Software, Project administration, Formal analysis. Nan Wu: Writing, review & editing, supervision, resources, funding acquisition, conceptualization. Jorge Galindo-Villegas: Writing – review and editing. Xiao-Qin Xia: Supervision, project administration, funding acquisition, and conceptualization.

## Acknowledgments

We would like to thank Dr. Xiaocui Chai and Ms. Yan Wang at the Analysis and Testing Center of the Institute of Hydrobiology (IHB), Chinese Academy of Sciences, for assisting with the RNA-seq and cytometry analysis, respectively. We also thank Prof. Zhengjun Chen in Huazhong Agriculture University for suggestions on culturing *C. somerae*, and Mr Bruno Hamish Unger for the help on the English language editing.

## Animal and human rights statement

Fish rearing procedures and sampling in this study were approved by the Animal Care Committee of the Institute of Hydrobiology, Chinese Academy of Sciences (License No. IHB/LL/2024043). All zebrafish were anesthetized with 3-Aminobenzoic acid ethyl ester methanesulfonate (50 mg/L) to reduce pain before being sampled.

---

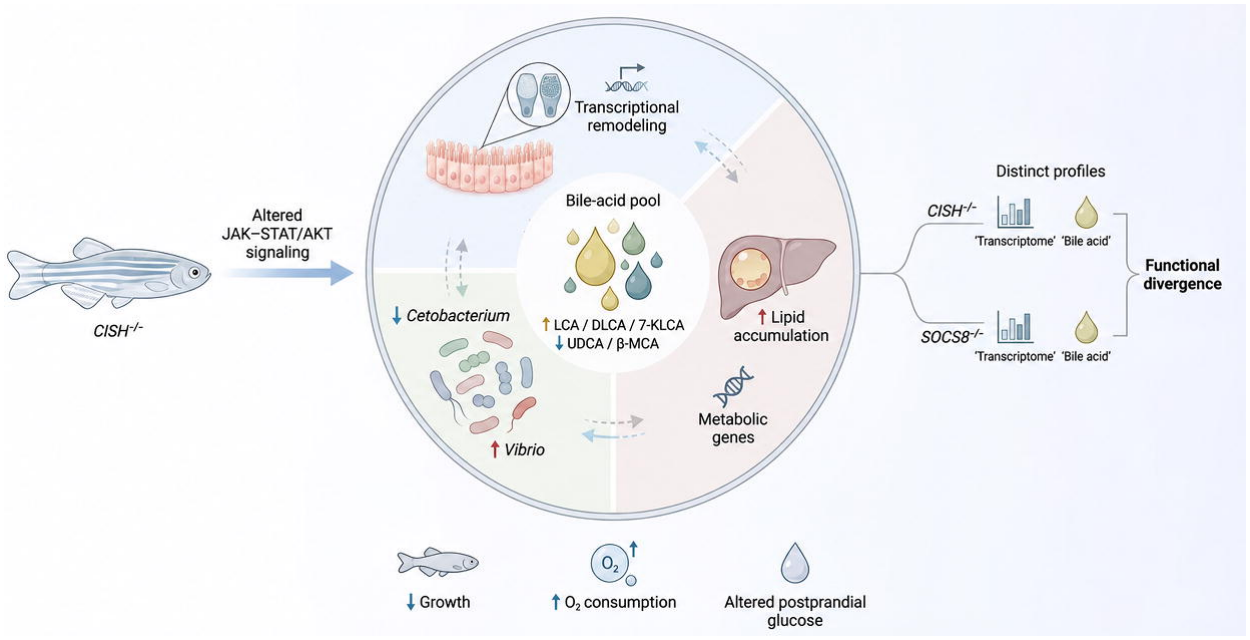

## References

Agus, A., Clément, K., and Sokol, H. (2021). Gut microbiota-derived metabolites as central regulators in metabolic disorders. Gut 70, 1174.

Barbie, D. A., Tamayo, P., Boehm, J. S., Kim, S. Y., Moody, S. E., Dunn, I. F., Schinzel, A. C., Sandy, P., Meylan, E., Scholl, C., et al. (2009). Systematic RNA interference reveals that oncogenic KRAS-driven cancers require TBK1. Nature 462, 108–112.

Braasch, I., Gehrke, A. R., Smith, J. J., Kawasaki, K., Manousaki, T., Pasquier, J., Amores, A., Desvignes, T., Batzel, P., Catchen, J., et al. (2016). The spotted gar genome illuminates vertebrate evolution and facilitates human-teleost comparisons. Nat Genet 48, 427–437.

Chen, Y., Qiu, Y., Pan, F., Zheng, Y., Wang, J., Gong, K., Guo, L., Song, Y., Tao, Z., and Shi, K. (2026). Parabacteroides goldsteinii and its metabolite 7-KLCA attenuate endometriosis via TGR5 to reprogram macrophages by modulating the PPARgamma/GPR132 axis. NPJ Biofilms Microbiomes 12.

Chen, Y. G., Satpathy, A. T., and Chang, H. Y. (2017). Gene regulation in the immune system by long noncoding RNAs. Nature Immunology 18, 962–972.

Cipriani, S., Mencarelli, A., Chini, M. G., Distrutti, E., Renga, B., Bifulco, G., Baldelli, F., Donini, A., and Fiorucci, S. (2011). The bile acid receptor GPBAR-1 (TGR5) modulates integrity of intestinal barrier and immune response to experimental colitis. PLoS One 6, e25637.

Croker, B. A., Kiu, H., and Nicholson, S. E. (2008). SOCS regulation of the JAK/STAT signalling pathway. Semin Cell Dev Biol 19, 414–422.

Dustin, C. M., Heppner, D. E., Lin, M. C. J., and van der Vliet, A. (2020). Redox regulation of tyrosine kinase signalling: more than meets the eye. J Biochem 167, 151–163.

Emanuelli, B., Peraldi, P., Filloux, C., Chavey, C., Freidinger, K., Hilton, D. J., Hotamisligil, G. S., and Van Obberghen, E. (2001). SOCS-3 inhibits insulin signaling and is up-regulated in response to tumor necrosis factor-alpha in the adipose tissue of obese mice. J Biol Chem 276, 47944–47949.

Fuchs, C. D., Simbrunner, B., Baumgartner, M., Campbell, C., Reiberger, T., and Trauner, M. (2025). Bile acid metabolism and signalling in liver disease. J Hepatol 82, 134–153.

Funabashi, M., Grove, T. L., Wang, M., Varma, Y., McFadden, M. E., Brown, L. C., Guo, C., Higginbottom, S., Almo, S. C., and Fischbach, M. A. (2020). A metabolic pathway for bile acid dehydroxylation by the gut microbiome. Nature 582, 566–570.

Ganeshan, K., and Chawla, A. (2014). Metabolic Regulation of Immune Responses. 32, 609–634.

Glasauer, S. M. K., and Neuhauss, S. C. F. (2014). Whole-genome duplication in teleost fishes and its evolutionary consequences. Molecular Genetics and Genomics 289, 1045–1060.

Gregor, M. F., and Hotamisligil, G. S. (2011). Inflammatory mechanisms in obesity. Annu Rev Immunol 29, 415–445.

Hang, S., Paik, D., Yao, L., Kim, E., Trinath, J., Lu, J., Ha, S., Nelson, B. N., Kelly, S. P., Wu, L., et al. (2019). Bile acid metabolites control T(H)17 and T(reg) cell differentiation. Nature 576, 143–148.

Hanzelmann, S., Castelo, R., and Guinney, J. (2013). GSVA: gene set variation analysis for microarray and RNA-seq data. BMC Bioinformatics 14, 7.

Honorato, R. V., Koukos, P. I., Jimenez-Garcia, B., Tsaregorodtsev, A., Verlato, M., Giachetti, A., Rosato, A., and Bonvin, A. (2021). Structural Biology in the Clouds: The WeNMR-EOSC Ecosystem. Front Mol Biosci 8, 729513.

Honorato, R. V., Trellet, M. E., Jiménez-García, B., Schaarschmidt, J. J., Giulini, M., Reys, V., Koukos, P. I., Rodrigues, J. P. G. L. M., Karaca, E., van Zundert, G. C. P., et al. (2024). The HADDOCK2.4 web server for integrative modeling of biomolecular complexes. Nature Protocols 19, 3219–3241.

Hu, X., Jiao, F., Deng, J., Zhou, Z., Chen, S., Liu, C., Liu, Z., and Guo, F. (2023). Intestinal Epithelial Cell-specific Deletion of Cytokine-inducible SH2-containing Protein Alleviates Experimental Colitis in Ageing Mice. J Crohns Colitis 17, 1278–1290.

Huang, P., Xiao, A., Zhou, M., Zhu, Z., Lin, S., and Zhang, B. (2011). Heritable gene targeting in zebrafish using customized TALENs. Nat Biotechnol 29, 699–700.

Inagaki, T., Choi, M., Moschetta, A., Peng, L., Cummins, C. L., McDonald, J. G., Luo, G., Jones, S. A., Goodwin, B., Richardson, J. A., et al. (2005). Fibroblast growth factor 15 functions as an enterohepatic signal to regulate bile acid homeostasis. Cell Metab 2, 217–225.

Khambu, B., Yan, S., Huda, N., Liu, G., and Yin, X. M. (2018). Homeostatic Role of Autophagy in Hepatocytes. Semin Liver Dis 38, 308–319.

Krebs, D. L., and Hilton, D. J. (2001). SOCS Proteins: Negative Regulators of Cytokine Signaling. Stem Cells 19, 378–387.

Kuipers, F., Bloks, V. W., and Groen, A. K. (2014). Beyond intestinal soap—bile acids in metabolic control. Nature Reviews Endocrinology 10, 488–498.

Li, X., Liu, C., Zhang, R., Li, Y., Ye, D., Wang, H., He, M., and Sun, Y. (2024). Biosynthetic deficiency of docosahexaenoic acid causes nonalcoholic fatty liver disease and ferroptosis-mediated hepatocyte injury. J Biol Chem 300, 107405.

Liang, H., Li, M., Chen, J., Zhou, W., Xia, D., Ding, Q., Yang, Y., Zhang, Z., Ran, C., and Zhou, Z. (2024). The intestinal microbiome and Cetobacterium somerae inhibit viral infection through TLR2-type I IFN signaling axis in zebrafish. Microbiome 12, 244.

Liau, N. P. D., Laktyushin, A., Lucet, I. S., Murphy, J. M., Yao, S., Whitlock, E., Callaghan, K., Nicola, N. A., Kershaw, N. J., and Babon, J. J. (2018). The molecular basis of JAK/STAT inhibition by SOCS1. Nature Communications 9.

Linossi, E. M., Babon, J. J., Hilton, D. J., and Nicholson, S. E. (2013). Suppression of cytokine signaling: The SOCS perspective. Cytokine & Growth Factor Reviews 24, 241–248.

Liu, H. D., Huang, H. M., Voss, C., Kaneko, T., Qin, W. T., Sidhu, S., and Li, S. S. C. (2019). Surface Loops in a Single SH2 Domain Are Capable of Encoding the Spectrum of Specificity of the SH2 Family. Mol Cell Proteomics 18, 372–382.

Liu, S., Wang, M., Xu, L., Deng, D., Lu, L., Tian, J., Zhou, D., and Rui, K. (2026). New insight into the role of SOCS family in immune regulation and autoimmune pathogenesis. J Adv Res 80, 807–823.

Matsumoto, A., Masuhara, M., Mitsui, K., Yokouchi, M., Ohtsubo, M., Misawa, H., Miyajima, A., and Yoshimura, A. (1997). CIS, a Cytokine Inducible SH2 Protein, Is a Target of the JAK-STAT5 Pathway and Modulates STAT5 Activation. Blood 89, 3148–3154.

Naser, W., Maymand, S., Rivera, L. R., Connor, T., Liongue, C., Smith, C. M., Aston-Mourney, K., McCulloch, D. R., McGee, S. L., and Ward, A. C. (2022). Cytokine-inducible SH2 domain containing protein contributes to regulation of adiposity, food intake, and glucose metabolism. FASEB J 36, e22320.

O’Connell, R. M., Kahn, D., Gibson, W. S. J., Round, J. L., Scholz, R. L., Chaudhuri, A. A., Kahn, M. E., Rao, D. S., and Baltimore, D. (2010). MicroRNA-155 Promotes Autoimmune Inflammation by Enhancing Inflammatory T Cell Development. Immunity 33, 607–619.

Ramirez, C., Coronado, J., Silva, A., and Romero, J. (2018). Cetobacterium Is a Major Component of the Microbiome of Giant Amazonian Fish (Arapaima gigas) in Ecuador. Animals (Basel) 8.

Ridlon, J. M., Kang, D. J., and Hylemon, P. B. (2006). Bile salt biotransformations by human intestinal bacteria. J Lipid Res 47, 241–259.

Rui, L., Yuan, M., Frantz, D., Shoelson, S., and White, M. F. (2002). SOCS-1 and SOCS-3 block insulin signaling by ubiquitin-mediated degradation of IRS1 and IRS2. J Biol Chem 277, 42394–42398.

Sayin, S. I., Wahlstrom, A., Felin, J., Jantti, S., Marschall, H. U., Bamberg, K., Angelin, B., Hyotylainen, T., Oresic, M., and Backhed, F. (2013). Gut microbiota regulates bile acid metabolism by reducing the levels of tauro-beta-muricholic acid, a naturally occurring FXR antagonist. Cell Metab 17, 225–235.

Shan, J., Wang, G., Li, H., Zhao, X., Ye, W., Su, L., Zhu, Q., Liu, Y., Cheng, Y., Zhang, W., et al. (2023). The immunoregulatory role of fish specific type II SOCS via inhibiting metaflammation in the gut-liver axis. Water Biology and Security 2.

Sharma, J., and Larkin, J. (2019). Therapeutic Implication of SOCS1 Modulation in the Treatment of Autoimmunity and Cancer. Front Pharmacol 10.

Su, L., Zhu, Q., Wu, N., Li, J., Altaf, F., Hu, Y., Liu, J., Igbiriki, D. G., Liu, H., Zhang, Q., et al. (2026). The effects of Picria fel-terrae Lour. on ameliorating hepatic metaflammation while modulating mucosal immunity in fish. Water Biology and Security 5.

Thomas, C., Gioiello, A., Noriega, L., Strehle, A., Oury, J., Rizzo, G., Macchiarulo, A., Yamamoto, H., Mataki, C., Pruzanski, M., et al. (2009). TGR5-Mediated Bile Acid Sensing Controls Glucose Homeostasis. Cell Metabolism 10, 167–177.

Ueki, K., Kondo, T., and Kahn, C. R. (2004). Suppressor of cytokine signaling 1 (SOCS-1) and SOCS-3 cause insulin resistance through inhibition of tyrosine phosphorylation of insulin receptor substrate proteins by discrete mechanisms. Mol Cell Biol 24, 5434–5446.

Valle-Mendiola, A., and Soto-Cruz, I. (2020). Energy Metabolism in Cancer: The Roles of STAT3 and STAT5 in the Regulation of Metabolism-Related Genes. Cancers (Basel) 12.

Wahlstrom, A., Sayin, S. I., Marschall, H. U., and Backhed, F. (2016). Intestinal Crosstalk between Bile Acids and Microbiota and Its Impact on Host Metabolism. Cell Metab 24, 41–50.

Wang, A., Zhang, Z., Ding, Q., Yang, Y., Bindelle, J., Ran, C., and Zhou, Z. (2021). Intestinal Cetobacterium and acetate modify glucose homeostasis via parasympathetic activation in zebrafish. Gut Microbes 13, 1–15.

Wang, T., Gorgoglione, B., Maehr, T., Holland, J. W., Vecino, J. L., Wadsworth, S., and Secombes, C. J. (2011). Fish Suppressors of Cytokine Signaling (SOCS): Gene Discovery, Modulation of Expression and Function. J Signal Transduct 2011, 905813.

Wu, N., Xu, X., Wang, B., Li, X.-M., Cheng, Y.-Y., Li, M., Xia, X.-Q., and Zhang, Y.-A. (2020). Anti-foodborne enteritis effect of galantamine potentially via acetylcholine anti-inflammatory pathway in fish. Fish & Shellfish Immunology 97, 204–215.

Xiao, F., Deng, J., Jiao, F., Hu, X., Jiang, H., Yuan, F., Chen, S., Niu, Y., Jiang, X., and Guo, F. (2022). Hepatic cytokine-inducible SH2-containing protein (CISH) regulates gluconeogenesis via cAMP-responsive element binding protein (CREB). The FASEB Journal 36, e22541.

Ye, D., He, J., and He, X. (2024). The role of bile acid receptor TGR5 in regulating inflammatory signalling. Scand J Immunol 99, e13361.

Ye, W., Shi, M., Ren, K., Liu, Y., Duan, Y., Cheng, Y., Zhang, W., and Xia, X. Q. (2022). Profiling the Spatial Expression Pattern and ceRNA Network of lncRNA, miRNA, and mRNA Associated with the Development of Intermuscular Bones in Zebrafish. Biology (Basel) 12.

Yoshimura, A., Naka, T., and Kubo, M. (2007). SOCS proteins, cytokine signalling and immune regulation. Nat Rev Immunol 7, 454–465.

Yoshimura, A., Ohkubo T Fau - Kiguchi, T., Kiguchi T Fau - Jenkins, N. A., Jenkins Na Fau - Gilbert, D. J., Gilbert Dj Fau - Copeland, N. G., Copeland Ng Fau - Hara, T., Hara T Fau - Miyajima, A., and Miyajima, A. (1995). A novel cytokine-inducible gene CIS encodes an SH2-containing protein that binds to tyrosine-phosphorylated interleukin 3 and erythropoietin receptors. EMBO J 14(*12*), 2816–2826.

Zhao, X., Zhang, L., Wu, N., Liu, Y., Xie, J., Su, L., Zhu, Q., Unger, B. H., Altaf, F., Hu, Y., et al. (2024). Gallic acid acts as an anti-inflammatory agent via PPARγ-mediated immunomodulation and antioxidation in fish gut-liver axis. Aquaculture 578.

Zhu, H., Blum, R. H., Bernareggi, D., Ask, E. H., Wu, Z., Hoel, H. J., Meng, Z., Wu, C., Guan, K. L., Malmberg, K. J., and Kaufman, D. S. (2020). Metabolic Reprograming via Deletion of CISH in Human iPSC-Derived NK Cells Promotes In Vivo Persistence and Enhances Anti-tumor Activity. Cell Stem Cell 27, 224–237 e226.

Zhu, Q., Yang, H., Altaf, F., Wu, N., Hu, Y., Su, L., Li, J., Liu, J., Wang, G., Igbiriki, D. G., et al. (2026). SOCS8 deficiency models MAFLD-like progression in the zebrafish gut-liver axis. Water Biology and Security 5.

